# Interference of habitual behavior during goal-directed decision-making in patients with alcohol use disorder

**DOI:** 10.64898/2026.12.07.772047

**Authors:** Johannes Steffen, Ben J. Wagner, Arvid Pietsch, Johannes Petzold, Sarah Schwöbel, Stefan J. Kiebel, Michael N. Smolka

## Abstract

**Background:** Addiction theories propose that alcohol use disorder (AUD) involves a shift from goal-directed control toward repetition-driven habitual behavior. However, human studies have yielded inconsistent results, and standard paradigms often fail to independently quantify habitual and goal-directed control or to explicitly account for the repetition-based nature of habits.

**Methods:** Recently detoxified patients with AUD (n = 101) and healthy controls (n = 100) completed the Action Sequence Task across two consecutive days, alternating between repeating-sequence (12-element action sequence) and random baseline blocks under a 700 ms response deadline. Interspersed binary choice trials assessed goal-directed decisions in which the habitual action sequence could be aligned (congruent) or in conflict (incongruent) with the optimal choice, relative to random baseline blocks. Reinforcement learning (RL) and collapsing-bounds drift-diffusion modeling (DDM) were applied to disentangle latent choice and decision-formation mechanisms.

**Results:** Behaviorally, AUD patients showed longer reaction times, higher error rates, and lower optimal choice rates, whereas sequence acquisition was comparable between groups. Interference during choice trials differed only via a smaller optimal-choice reduction in incongruent trials. Computational modeling uncovered clear latent group differences: AUD patients exhibited higher repetition-based habit strength, a lower weight of goal-directed valuation, and elevated conflict-triggered inhibition. DDM further revealed lower baseline evidence accumulation and reduced proactive starting-point shifts in congruent trials, alongside smaller drift-rate reductions in incongruent trials.

**Conclusion:** Combining a repetition-based habit interference paradigm with RL and DDM modeling uncovers latent alterations in action control in AUD characterized by stronger repetition bias, attenuated goal-directed evidence accumulation, and a shift from proactive sequence utilization toward reactive conflict suppression.

## INTRODUCTION

Alcohol consumption imposes a massive public-health burden, accounting for roughly 5 % of all deaths worldwide while approximately 7 % of adults fulfill an alcohol use disorder (AUD; World Health Organization, 2024). The core feature of AUD is loss of control, with drinking that continues despite severe consequences and repeated attempts to stop (American Psychiatric Association, 2013). An influential account of this loss of control is the habit theory of addiction. It proposes that repeated drug use shifts behavior from flexible, goal directed actions to rigid stimulus-response habits and finally to compulsive use paralleled by a shift from dorsomedial to dorsolateral striatal control (Balleine & O’Doherty, 2010; Everitt & Robbins, 2005, 2016). Animal research supports two aspects of this idea. First, alcoholic reinforcers are particularly prone to develop habitual consumption behavior (Dickinson et al., 2002; Mangieri et al., 2012) and second, chronic alcohol exposure can induce a general bias of action control towards habitual behavior (Corbit et al., 2012; Giannone et al., 2022). A quantitative meta-analysis of 10 rodent studies confirmed that alcohol-exposed animals exhibit a robust reduction in devaluation sensitivity compared with controls, supporting the notion that ethanol promotes habit formation (Giannone et al., 2024).

Testing this account in humans requires some clarity about what a habit is in the context of addiction. Earlier associative learning theory identifies stimulus–response habits by their insensitivity to outcome devaluation and contingency degradation (Dickinson, 1985; Dickinson & Balleine, 1994). Model-free reinforcement learning (RL) reproduces this through cached values (Daw et al., 2005) but remains value-based, so harmful actions should extinguish once their consequences are experienced. Value-free accounts instead strengthen habit-like behavior through repetition itself (Gershman, 2020; Miller et al., 2019; Schwöbel et al., 2021), with a candidate dopaminergic teaching signal (Greenstreet et al., 2025). In humans, repetition biases later choice, even against equally or more valuable alternatives (Wagner et al., 2025), including choices between action sequences (Legler et al., 2025). However, habits need not be harmful and are often adaptive (Wood & Rünger, 2016). Compulsive drug seeking thus requires acting against one’s own goals (Figee et al., 2016; Luigjes et al., 2019). And while repetition can explain why a frequent action persists, it fails to account for why a harmful action became frequent, nor the urge that accompanies it (Dayan, 2021). Whether repetition-based habits contribute to compulsive drinking therefore depends on whether they prevail when they conflict with one’s goals.

Answering this question requires a paradigm that induces and measures habits and set them against goal-directed choices within the same task. Existing paradigms meet these requirements only in part. Outcome-devaluation tasks infer habits from the absence of goal-directed control, and overtraining has repeatedly failed to produce devaluation-insensitive behavior in healthy humans (de Wit et al., 2018). In AUD, such studies found either intact goal-directed control (van Timmeren et al., 2020) or group differences attributable to poorer explicit knowledge of action–outcome contingencies (Hogarth, 2020; Sjoerds et al., 2013). The two-step task (Daw et al., 2011) provides a well-validated index of goal-directed control, which is associated with devaluation sensitivity (Friedel et al., 2014; Gillan et al., 2015) and the development of drinking (Chen et al., 2021). Its habitual counterpart, however, is model-free RL, which is value-based (Miller et al., 2019). In AUD, reduced model-based control did not survive adjustment for processing speed (Sebold et al., 2014) and group differences have been inconsistent (Ebrahimi et al., 2025), although one study found stronger perseveration in patients (Kwon et al., 2024). Motor-sequence tasks, finally, induce habits through repetition and measure them directly (Doñamayor et al., 2022; Grundmann et al., 2025), but they do not set them against goal-directed choices.

To address this gap, we recently developed a new motor-sequence paradigm that generates reliable, observable habits in healthy participants, the Action Sequence Task (AST; Frölich et al., 2023). Here, participants learn a twelve-element response sequence under tight time constraints and overtraining leads to automatic execution of the sequence that interferes with explicitly instructed choices. In a second step, we extended this paradigm with computational modeling. We used two parallel approaches: a reinforcement learning model capturing value-based computations underlying choices and a drift-diffusion model (DDM) simultaneously capturing perceptual and cognitive processes underlying choices and reaction times. These models helped us to formalize the repetition-dependence of the habit, investigate independent parameters for habitual tendency, goal-directedness and inhibition in case of incongruent habitual and goal-directed responses during choice trials and achieve higher overall sensitivity of hypothesized group differences by making fuller use of the available information (Wagner et al., 2026). Building on these developments, we now applied the AST to a clinical sample of patients with AUD and healthy controls. Our central hypothesis is that the strong alcohol exposure the patients experienced prior to entering the clinic is associated with the interference between the induced habit and goal-directed choices: during choice trials, participants with AUD should show a larger reduction in performance (longer reaction times and fewer optimal choices) when the pretrained sequence conflicts with the optimal response, reflecting a stronger reliance on stimulus-response habit control compared with controls. In terms of computational modeling, we expected a shift in balance between goal-directedness and habit strength parameter in the sense that inferred values of the former should be reduced and the latter should be increased in patients with AUD, while using drift-diffusion modeling to further dissociate how these alterations manifest in prior response biases versus within-trial evidence accumulation. Demonstrating such a habit bias in humans would provide a critical translational link between the extensive animal literature on alcohol-induced habit formation and the elusive human behavioral signatures of compulsive drinking.

## MATERIAL AND METHODS

### Participants and Procedure

We recruited patients (*N* = 101) from the addiction ward of the University Hospital Carl Gustav Carus Dresden and the Elblandklinikum Radebeul during their alcohol detoxification treatment as well as healthy controls (*N* = 100) from the Dresden and Radebeul city area. Potential participants from the hospitals were preselected by their medical record after consultation with the responsible medical doctor and invited to the study. Study advertisement for healthy controls was distributed in the form of posters and flyers in the Dresden and Radebeul city districts close to the hospitals and via employee mailing lists of the hospitals and TU Dresden. Interested individuals underwent an online pre-screening filtering for age, risky use of illegal drugs and potential alcohol problems and, after passing the screening, were called to arrange appointments for two consecutive days. On day 1, after giving informed online consent, participants were screened for the following exclusion criteria: age outside the range of 18-65 years, insufficient language-, visual or motor skills for the study, a current diagnosis of severe depression, acute suicidal tendency, a lifetime diagnosis of bipolar disorder or any lifetime diagnoses for schizophrenia, schizotypal and delusional disorders. Included participants were subsequently diagnosed for the fulfilment of the criteria of AUD and tobacco use disorder (TUD) during the past 12 months according to the fifth edition of the Diagnostic and Statistical Manual of Mental Disorders (DSM-5; American Psychiatric Association, 2013) with a structured clinical interview (SCID-5-CV; First, 2016). Healthy controls were only included when they did not fulfill any criterion of AUD while patients had to fulfill an AUD diagnosis with at least moderate severity and were required to have no withdrawal symptoms anymore. Afterwards, we interviewed participants for quantity and frequency of their use of legal substances during the last three months (for patients this was 3 months prior to their detoxification treatment). Then, the participants were briefly tested for their processing speed and working memory capacity before performing part 1 of the main task followed by additional cognitive tasks which were assessed for another research project. On day 2, participants started with part 2 of the main task again followed by additional cognitive tasks and sociodemographic and psychological questionnaires. Overall, the procedure took 2 days, 2-3 hours each and participants received 60-80 € compensation depending on their performance in the main task. The study was approved by the ethics committee (EK570122022) of the Dresden University of Technology and performed in accordance with relevant guidelines and regulations.

Relevant characteristics of our participant sample are depicted in Table 1. Patients and HC group did not differ significantly with respect to age (*t*(199) = 1.89, *p* = .060), gender (*χ²*(1) = 0.13, *p* = .722) or self-reported impulsiveness (*t*(199) = 1.92, *p* = .056). However, the patient group showed significant indications for lower educational attainment (*χ²*(1) = 7.59, *p* < .01) and employment rate (*χ²*(1) = 11.95, *p* < .001) and higher ADHD screening scores (*t*(199) = 7.01, *p* < .001).

**Table 1.** Sample Characteristics and General Cognitive Performance of Groups.

|  | Patients<br>(*N* = 101) | HC<br>(*N* = 100) | *Test Statistic*<br>*(t or χ²)* | *p* |
|---|---|---|---|---|
| **Sample Characteristics** |  |  |  |  |
| Age | 42.7 (11.6) | 39.7 (11.1) | 1.89 | .060 |
| Gender (Female\|Male) | 28\|73 | 31\|69 | 0.13<sup>a</sup> | .722 |
| DSM-5 AUD Severity<br>(No\|Mild\|Moderate\|Severe) | 0\|0\|16\|85 | 100\|0\|0\|0 | 201.0<sup>a</sup> | **<.001** |
| DSM-5 TUD Severity<br>(No\|Mild\|Moderate\|Severe) | 24\|24\|32\|21 | 91\|4\|4\|1 | 93.28<sup>a</sup> | **<.001** |
| AUDIT Score | 26.2 (7.1) | 1.8 (1.4) | 34.12 | **<.001** |
| FTND Score | 3.4 (2.6) | 0.3 (1.3) | 10.88 | **<.001** |
| Drinking days last 3 months | 77.4 (25.2) | 5.7 (7.6) | 27.39 | **<.001** |
| Mean drinks last 3 months<sup>b</sup> | 16.0 (10.8) | 1.9 (2.1) | 12.86 | **<.001** |
| Smoking days last 3 months | 73.4 (33.4) | 7.8 (23.4) | 16.16 | **<.001** |
| Max. cigarettes last 3 months<sup>c</sup> | 15.2 (10.7) | 1.6 (5.0) | 11.62 | **<.001** |
| HEEQ (No\|Yes)<sup>d</sup> | 71\|29 | 51\|49 | 7.59<sup>a</sup> | **<.01** |
| Employed (No\|Yes)<sup>d</sup> | 53\|47 | 28\|72 | 11.95<sup>a</sup> | **<.001** |
| BIS-15 Score | 35.2 (4.1) | 34.2 (3.2) | 1.92 | .056 |
| ASRS5 Score | 9.8 (4.0) | 6.0 (3.7) | 7.01 | **<.001** |
| **Cognitive Performance [%]** |  |  |  |  |
| Digit Symbol Substitution Test | 44.8 (10.1) | 51.5 (10.9) | -4.55 | **<.001** |
| Digit Span Fwrd+Bwrd<sup>e</sup> | 60.5 (12.6) | 68.8 (12.2) | -4.75 | **<.001** |

***Note.*** *Descriptive statistics are formatted as: Mean (Standard Deviation).*
*AUDIT = Alcohol Use Disorders Identification Test.*
*FTND = Fagerström Test for Nicotine Dependence*
*HEEQ = German Higher Education Entrance Qualification.*
*BIS-15 = Barratt Impulsiveness Scale Short Version*
*ASRS5 = Adult ADHD Self-Report Scale for DSM-5*
*<sup>a</sup> Pearson’s χ²-statistic and corresponding p-value due to categorical data.*
*<sup>b</sup> Mean number of standard drinks on a drinking day during last 3 months (see Figure S 1).*
*<sup>c</sup> Mean number of daily smoked cigarettes during peak consumption period during last 3 months (see Figure S 1).*
*<sup>d</sup> Data missing for one AUD participant due to technical failure.*
*<sup>e</sup> Performance with respect to the sum of digit span forward and backward score*

### Cognitive Tests

Two classical components of the Wechsler Adult Intelligence Scale (Wechsler, 1997) were used to briefly test general cognitive capacities. The Digit Symbol Substitution Test was used to assess processing speed. During this paper-pencil test, participants were shown a key establishing unique pairings between Arabic numerals (1–9) and specific geometric symbols. In the subsequent testing phase, participants were shown a series of boxes containing numerals and empty boxes below. Following a few demonstrative practice trials, participants had to rapidly fill in the empty boxes with the corresponding symbols. The raw score is the number of correct items completed within 120 seconds. The digit span test was used to assess working memory capacity. It consisted of two conditions: forward and backward. For each condition, participants had to recall sequences of digits in forward or backward order. Sequences were presented orally at a rate of one digit per second, with sequence length increasing progressively. The raw scores are the longest correct forward and backward span lengths respectively. For both cognitive tests, raw scores were converted into performance scores as percentages of the maximum achievable scores. The patient group showed significantly lower performance in both processing speed (*t*(199) = –4.55, *p* < .001) and working memory (*t*(199) = –4.75, *p* < .001).

### Action Sequence Task

To induce habitual behavior and measure its interference with goal-directed behavior, we used the Action-Sequences Task (Wagner et al., 2026). Participants responded to green stimuli in four possible screen locations (Figure 1A) by pressing corresponding keys (S, X, K, M) within a 700 ms deadline. The experiment primarily consisted of single-target trials (STTs), with dual-target trials (DTTs) randomly interspersed every six to seven trials. During DTTs, participants freely chose between two targets: one offering a high reward probability (80%) and the other a low probability (20%). Participants were instructed to maximize their score for a monetary bonus. They were told which locations yielded higher rewards, though the exact probabilities were undisclosed. These high– and low-reward locations were counterbalanced and remained fixed for each participant across both days. Correct, timely responses probabilistically yielded points, signaled by a green smiley face (reward) or a red frowny face (no reward). Errors (timeouts, incorrect key presses, or multiple key presses) triggered a 1200 ms penalty message. Participants completed six blocks of trials per day on two consecutive days within the same four-hour daily window, with each block containing 480 trials (408 STTs and 72 DTTs). Participants were not informed that they were completing two distinct condition blocks (Rep or Rand; see Figure 1B). In the Rep condition, stimuli followed a continuous 12-position sequence, whereas in the Rand condition, stimuli appeared pseudo-randomly. Crucially, DTTs in the Rep condition tested the conflict between the implicitly learned motor sequence and reward goals. Here, a DTT was congruent if the sequence’s next predicted location matched the high-reward option and it was incongruent if the sequence location aligned with the low-reward option (Figure 1C). To ensure the task was feasible for the clinical patient group, we modified the original task version from Wagner et al. (2026) by extending the response time limit from 600 ms to 700 ms and reducing the number of blocks on the second day from eight to six.

**Figure 1.**
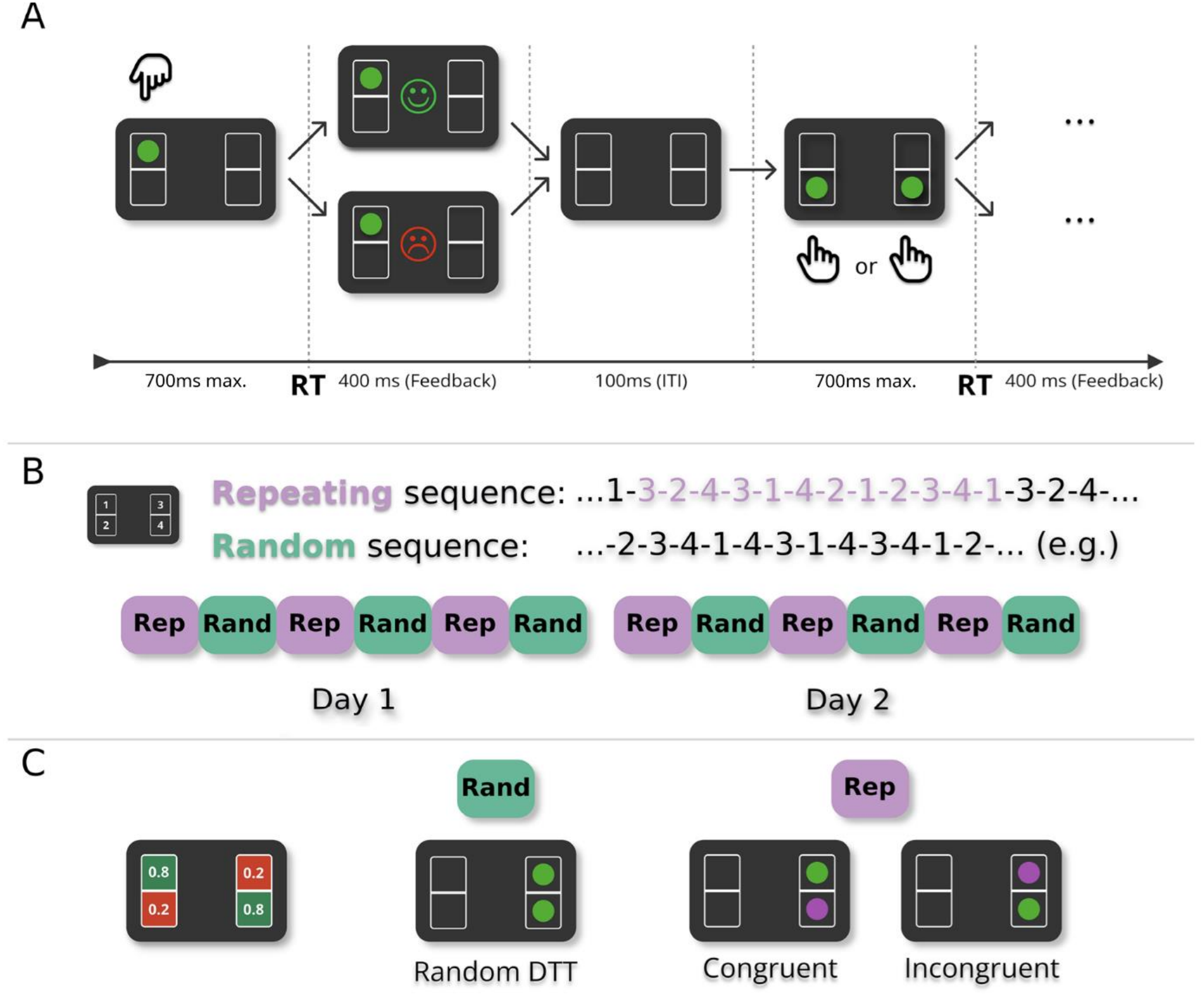
Design of the Action Sequence Task. (**A**) In each trial, participants saw one or two green target stimuli placed in four different boxes. Participants had to press one of four corresponding keys on the keyboard in response to the target position(s), within a deadline of 700 ms after stimulus onset. When pressing the correct key, a point reward was indicated probabilistically. If the trial was rewarded, a smiley was shown in the center of the screen. In the case of no reward, a frowny appeared instead. This feedback phase lasted 400 ms. After the feedback, the intertrial interval (ITI) lasted 100 ms. **(B)** There were two experimental conditions: In the repeating-sequence condition (Rep), stimuli kept repeating the same twelve-item sequence (here purple for illustration), while in the random-sequence condition (Rand), targets appeared pseudo-randomly. The experiment was performed over the course of two consecutive days with alternating sequential and random blocks, six blocks on each day. Each block consisted of 480 trials. Block order was counterbalanced (see supplementary material). **(C)** Two of the four stimulus positions were associated with a high reward probability of 0.8. The other two stimuli were associated with a low reward probability of 0.2. Reward probabilities did not change over the course of the experiment and the positions of high and low reward probability were counterbalanced (see supplementary material). Dual-target trials (two green targets, one associated with a high and the other with a low reward probability) appeared pseudo-randomly, with a frequency of 15% of all trials, i.e., 72 dual-target trials per block. In the repeating-sequence (Rep) condition, one of the two targets always corresponded to the current sequence element (here purple for illustration). In the repeating-sequence condition, dual-target trials (DTT) were either congruent if the sequence element was in a location with high reward probability (7.5% of all trials within Rep blocks), or incongruent if the sequence element was in a location with low reward probability (7.5% of all trials within Rep blocks).

### Computational Modeling

#### Reinforcement Learning Model of Choices

We modelled responses in dual-target trials (DTT) with the best-performing model identified in our previous study using the same experimental paradigm in healthy participants (Wagner et al., 2026). In the following, we recapitulate the model formulation of Wagner et al. (2026), including its intermediate steps, with Equation (6) representing the final choice rule of the model applied in the present study. The model contained two distinct action controllers, a temporal-difference learning-based goal-directed action controller, and a repetition-based habit controller. Choice behavior was modelled as the result of the interaction between a goal-directed behavioral controller and a repetition-based habitual controller. The goal-directed controller was modelled as a simple temporal-difference learning algorithm for *Q*-value learning, *Q_t_*_+1_ = *Q_t_* + *α*(*O_t_* − *Q_t_*). Here, *O_t_* is the outcome (0 or 1) at trial *t*, and *α* a free learning rate parameter. One *Q*-value was learned for each of the four possible stimulus positions. Note that although participants were informed that some locations were generally associated with higher versus lower reward likelihood, they were not told the exact reward probabilities. Temporal-difference learning, therefore, captures how reward contingencies are learned over time and how the resulting value estimates are used to guide choices on DTTs. The habitual controller was modelled based on performed action sequences. Each action *a* in addition to a goal-directed *Q*-value was associated with a repetition-bias *R*(*a*). This value was computed as the ratio of the number of times action sequence *a_t_*_−2_, *a_t_*_−1_, *a_t_* = *a* was performed since the beginning of the experiment, to the number of all performed action sequences beginning with *a_t_*_−2_, *a_t_*_−1_:

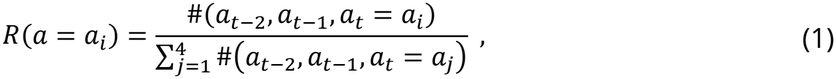

where i, j ∈ {1,2,3,4}. All actions in STTs and DTTs were considered for the computation of the repetition-bias. The counts of the previously performed action sequences #(a_t−2_, a_t−1_, a_t_) were tallied separately for the Rand and the Rep condition.

The model computes response options based on learned *Q*-values and repetition-bias values *R*(*a*):

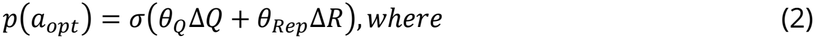

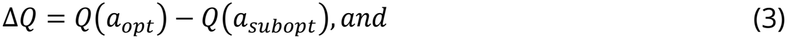

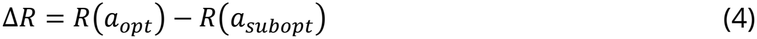

Here, *σ* denotes the logistic sigmoid function, and *a_opt_* and *a_subopt_* denote the options with high and low reward probabilities, respectively. The free parameters *θ_Q_* and *θ_Rep_* quantify the influence of learned values and repetition bias on choice behavior, respectively. Moreover, the influence of the habitual action sequence is modulated by the conflict between the goal-directed and the habitual controller, using an additional term that allows for a dynamic adaptation of the repetition-bias, depending on the DTT context (congruent or incongruent):

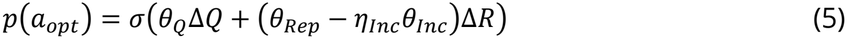

where *η_Inc_* indicates an inferred incongruent context in a DTT, which is approximated by setting *η_Inc_* only to 1 if Δ*R* and Δ*Q* (see Equations (3) and (4)) are of opposite sign, and otherwise to 0. The free parameter *θ_Inc_* quantifies the context-dependent modulation of the influence of the repetition bias in trials with inferred conflict.

Furthermore, the model implements variance of the conflict between goal-directed controller and habitual controller over trials by assuming that the conflict will be small if at least one of the two terms Δ*R* and Δ*Q* is small as well. If the reduction of the effect of the habitual action sequence is triggered by a conflict between the goal-directed and the habitual controllers, this conflict is likely large when both |ΔR| and |Δ*Q*| are large, but small when one of them is almost zero, since in such a case the controller with the small value has no strong preference for one response option over the other. The model accounts for this dynamic by further modifying Equation (5) with a switch-term min{ |Δ*R*|, |Δ*Q*|}:

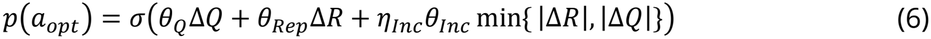

Model fitting was performed with hierarchical stochastic variational inference in pyro 1.8.6 with Python 3.11.6 and within RStudio 2023.12.1 and JAGS 4.3.2. All four model parameters were estimated separately for each of the two experimental days. Posterior predictive checks and parameter recovery analyses can be found in Wagner et al. (2026).

#### Drift-Diffusion Model

To investigate the cognitive mechanisms underlying habitual responding and response inhibition, we jointly modeled choice and reaction time data using a drift-diffusion model (DDM) with collapsing boundaries (see Figure 2 for an illustration). For a comprehensive description of the model and its underlying architecture, see Wagner et al. (2026). Compared to the reinforcement learning model above, the drift-diffusion model additionally allows us to distinguish cognitive and perceptual processes underlying choices (Forstmann et al., 2016). Specifically, it allows investigating whether habits drive the active decision process (evidence accumulation) or merely shift the prior response tendency and how this differs between groups (see Wagner et al., 2026).

**Figure 2.**
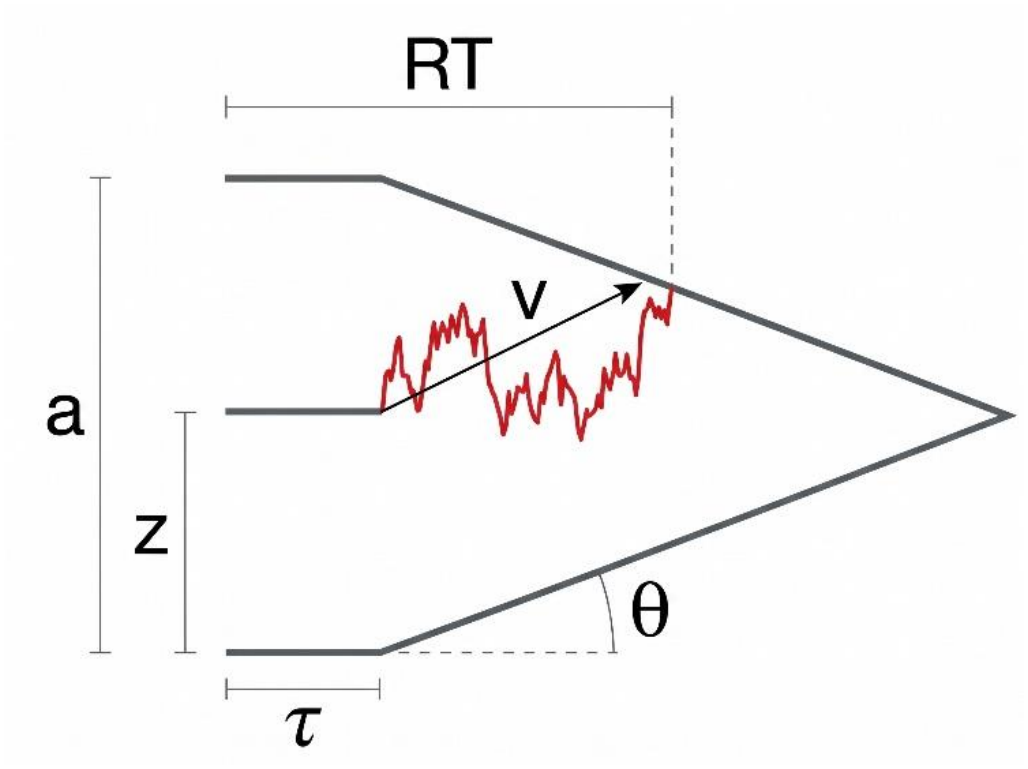
Illustration of the drift-diffusion model with collapsing boundaries. a Boundary separation, z starting point, τ non-decision time, v drift rate, θ boundary angle, RT reaction time. The upper and lower response boundaries represent the two possible response options in a forced alternative-choice task (like a DTT). The model assumes that a response for the upper (or lower) response option is made as soon as the evidence accumulation process, which is formalized as a random walk, reaches the corresponding response boundary. Red illustrates one possible evidence accumulation. Adapted from Wagner et al., (2026).

We implemented the model using the HSSM toolbox in Python (Fengler et al., 2026). Model fitting was performed with the MCMC method, separately for each subject and day. The upper boundary was mapped to the optimal response option (80% reward probability), whereas the lower boundary was defined as the suboptimal response option (20% reward probability). We included only valid responses during DTTs and additionally excluded trials with reaction time below 150 ms. The model estimated the following parameters: the rate of evidence accumulation (drift rate *v*), a prior response bias (starting point *z*) with values > 0.5 reflecting a bias towards the optimal action, the amount of evidence required to make a decision (boundary separation *a*) and non-decision time *τ* for additional processes like motor execution. To account for the strict response deadlines, which standard DDMs handle poorly due to their long-tailed likelihoods, the decision threshold *a* was designed to collapse via the angle parameter *θ*. Drift rate *v* and starting point *z* were modeled as baseline values for random-block trials (*v_random_* and *z_random_*), with four additional parameters capturing deviations from these baseline values in congruent and incongruent trials (*Δv_cong_*, *Δv_incong_*, *Δz_cong_* and *Δz_incong_*). Boundary separation *a*, non-decision time *τ*, and collapsing-boundary angle *θ* were held constant across trial types.

### Statistical Analyses

All statistical analyses were programmed in Python (v3.14.6) using the packages scipy (v1.16.3) and statsmodels (v0.14.6). The distribution of continuous variables, including reaction time, performances, outcomes and model parameters of the main task as well as sample characteristics, was assessed for each group using the Shapiro–Wilk test to evaluate normality, and Levene’s test to assess homogeneity of variance between groups. In cases where the assumption of normality was violated for at least one of the groups, non-parametric group comparisons were carried out using the Mann-Whitney U test. When heterogeneity of variance was detected, Welch’s t-test was employed to compare groups. In the absence of these violations, two-tailed independent-samples t-tests were used. Results of standard independent-samples t-tests are reported whenever alternative tests yielded the same conclusions regarding statistical significance and direction of group differences. For categorical variables, group differences were assessed using Pearson’s chi-squared (*χ*²) test. To explore potential associations of sets of variables, pairwise Pearson’s *r* correlations were computed with *p*-values Bonferroni-corrected for multiple comparison. A significance level of 0.05 was applied for all statistical tests. To test the interactions between experimental condition, day, and group for each behavioral outcome, we computed mean values per subject, block and condition and analyzed them using linear mixed effects models with subject-wise random intercept and random slopes for day, including all possible interactions between the fixed effects.

## RESULTS

We first compare the two groups with respect to the overall behavioral outcomes of the Action Sequence Task followed by the detailed comparison of the interference effects. We then examine the parameters of the reinforcement learning model and the drift-diffusion model. Descriptive statistics and group comparisons are presented in Table 2 and Table 3. The details of the linear mixed effects models are shown in the supplementary material (Table S2-Table S5).

**Table 2.** Group Comparison of Behavioral Outcomes of Action Sequence Task.

|  | HC<br>(*N* = 100) | Patients<br>(*N* = 101) | Test Statistic<br>(*t* or *Z)* | *p* |
|---|---|---|---|---|
| *Single-target trials* |  |  |  |  |
| RT [ms] | 393.5 (40.7) | 415.4 (46.8) | 3.55 | **<.001** |
| ER [%] | 5.3 (4.3) | 8.8 (7.2) | 4.20 | **<.001** |
| ΔRT rep-rand [ms] | -13.0 (9.2) | -11.4 (9.0) | 1.30 | .196 |
| ΔER rep-rand [%] | -0.7 (1.1) | -0.9 (1.6) | -1.67<sup>a</sup> | .094<sup>a</sup> |
| *Dual-target trials* |  |  |  |  |
| RT [ms] | 409.6 (45.1) | 429.8 (52.0) | 2.95 | **.004** |
| ΔRT cong-incong [ms] | -20.6 (16.5) | -16.6 (16.1) | 1.22<sup>a</sup> | .223<sup>a</sup> |
| ΔRT cong-rand [ms] | -26.0 (15.8) | -21.3 (15.8) | 2.12 | **.035<sup>†</sup>** |
| ΔRT incong-rand [ms] | -5.4 (13.5) | -4.7 (10.8) | 0.39 | .697 |
| Optimal Choices (OC) [%] | 87.2 (8.9) | 80.4 (12.2) | -4.49 | **<.001** |
| ΔOC cong-incong [%] | 9.4 (7.8) | 8.6 (7.8) | -0.77 | .442 |
| ΔOC cong-rand [%] | 5.0 (4.3) | 5.8 (4.7) | 1.69<sup>a</sup> | .092<sup>a</sup> |
| ΔOC incong-rand [%] | -4.4 (5.2) | -2.8 (5.6) | 2.06 | **.041** |

***Note.*** *Descriptive statistics are formatted as: Mean (Standard Deviation).*
*RT = reaction time; ER = error rate; OC = optimal choices; Δ = difference in outcome between block types or choice trial types).*
*<sup>a</sup> Z-statistic and corresponding asymptotic p-value: because of non-normality, a non-parametric Mann-Whitney-U test was performed which yielded different results.*
*<sup>†</sup> The interference effect of reaction times was not confirmed by the linear mixed effects model (see Table S4).*

**Table 3.** Group Comparison of Inferred Model Parameters of Action Sequence Task.

|  | HC<br>(*N* = 100) | Patients<br>(*N* = 101) | Test Statistic<br>(*t* or *Z)* | *p* |
|---|---|---|---|---|
| *Reinforcement Learning Model* |  |  |  |  |
| Learning rate *α* | 0.017 (0.013) | 0.018 (0.008) | -2.71<sup>a</sup> | **<.01<sup>a</sup>** |
| Goal-directedness *θ<sub>Q</sub>* | 3.41 (1.31) | 2.60 (1.44) | -4.16 | **<.001** |
| Habit strength *θ<sub>Rep</sub>* | 1.72 (0.21) | 1.87 (0.31) | 4.00 | **<.001** |
| Inhibition *θ<sub>Inc</sub>* | 1.48 (0.16) | 1.99 (0.08) | 27.96 | **<.001** |
| *Drift-diffusion Model* |  |  |  |  |
| Drift Rate *v* | 2.48 (0.94) | 1.81 (1.01) | -4.85 | **<.001** |
| *Δv<sub>Cong</sub>* | 0.41 (0.48) | 0.43 (0.41) | 0.38 | .708 |
| *Δv<sub>Incong</sub>* | -0.25 (0.46) | -0.07 (0.36) | 2.99 | **.003** |
| Bias *z* | 0.43 (0.05) | 0.45 (0.06) | 2.78 | **.006** |
| *Δz<sub>Cong</sub>* | 0.05 (0.05) | 0.03 (0.05) | -2.76 | **.006** |
| *Δz<sub>Incong</sub>* | 0.01 (0.04) | 0.00 (0.03) | -1.6<sup>a</sup> | .111<sup>a</sup> |
| Boundary *a* | 0.84 (0.28) | 0.85 (0.28) | 0.29 | .773 |
| NDT *τ* | 0.20 (0.04) | 0.20 (0.05) | 0.36 | .721 |
| Angle *θ* | 0.87 (0.19) | 0.85 (0.21) | -0.68 | .496 |

***Note.*** *Descriptive statistics are formatted as: Mean (Standard Deviation).*
*NDT = non-decision time; Δ = deviance of parameters value in congruent or incongruent trials compared to baseline value in random trials.*
*<sup>a</sup> Z-statistic and corresponding asymptotic p-value: because of non-normality, a non-parametric Mann-Whitney-U test was performed which yielded different results.*

### Behavioral Outcomes

The group of patients with AUD showed significantly longer reaction times than HC participants in single-target trials (*t*(199) = 3.55, *p* < .001) as well as in dual-target trials, i.e. choice trials (*t*(199) = 2.95, *p* = .004). Compared to the HC group, patients also made more errors in single-target trials (i.e. timeouts, wrong or double keypresses; *t*(199) = 4.20, *p* < .001) and in dual-target trials (*t*(199) = 4.32, *p* < .001; see Table S1) and the patients also made fewer optimal choices in valid dual-target trials (*t*(199) = –4.49, *p* < .001). Performance in all these outcomes was moderately associated with performance in the digit-symbol substitution test measuring processing speed (-.49 < *r* < –.39, *p* < .001; see Figure S 7 for the full correlation heatmap). Working memory performance in the digit-span task was weakly associated with error rates (see Figure S 7).

Concerning habit-learning effects, i.e. the relative decrease in reaction times and error rates in single-target trials with a repeating stimulus sequence (see Figure 3A), there was no group difference, neither for reaction time (*t*(199) = 1.30, *p* = .196) nor for error rate (*Z* = –1.67, *p* = .094). The linear mixed effects model analyses confirmed these results and are therefore not reported in detail here (see Table S2-Table S3). There also was no significant interaction effect of group and block type, neither for reaction time (*b* = 1.40, *p* = .470) nor for error rate (*b* = –0.51, *p* = .100).

**Figure 3.**
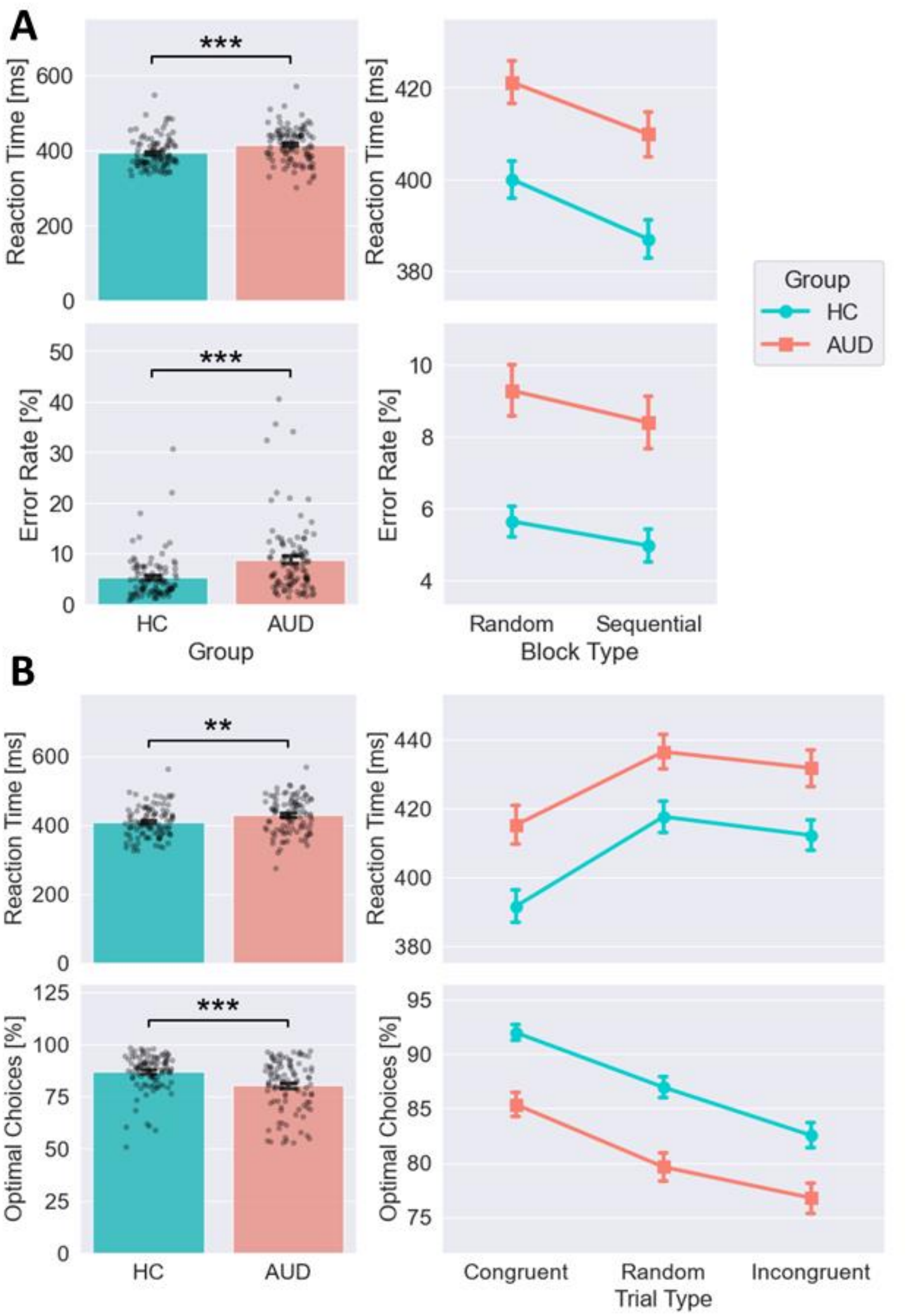
Barplots and interaction plots of main behavioral outcomes of the Action Sequence Task per group. The plots illustrate differences between patients with alcohol use disorder (AUD) and healthy controls (HC). The barplots (left) compare overall group means. The scatter points indicate values of single subjects. The interaction line plots (right) compare the effects of the experimental conditions between the groups. Error-bars always indicate the standard error of the mean. **(A)** Group comparison in single-target trials where the effect of the repeating sequence on error rates and reaction times indicates habit learning. **(B)** Group comparison in dual-target trials where differences in reaction times and optimal choice rates between congruent or incongruent trials and the random baseline condition indicate habit interference. Statistical significance is indicated by asterisks: ** p < .01, *** p < .001.

Regarding habit interference in dual-target trials, i.e. choice trials, we found differential effects of the learned action sequence on goal-directed decision-making by comparing each condition of sequential blocks with random blocks as baseline (see Figure 3B). In the congruent condition, in which the sequence could facilitate optimal responding, reaction times were faster and this was more pronounced in the HC group than the AUD group (*t*(199) = 2.12, *p* = .035). In the incongruent condition in which the learned sequence is in conflict with the optimal choice, reaction times were also slightly faster with no significant group difference (*t*(199) = 0.39, *p* = .697). Optimal choice rates were higher in congruent choice trials which did not show a significant group difference (*Z* = 1.69, *p* = .092). In incongruent choice trials, optimal choice rates were lower and this was more pronounced in the HC group than the AUD group (*t*(199) = 2.06, *p* = .026). The more elaborate linear mixed effects model analyses only partly supported these results (see Table S4-Table S5). While they confirm a stronger decrease of optimal choice rates in the incongruent condition for the HC group by the respective interaction effect (*b* = 2.10, *p* = .017), they do not show a significant interaction effect for reaction times in the congruent condition (*b* = 3.54, *p* = .270).

### Computational Modeling

For readability, we report results of parameter values averaged across day 1 and day 2 of the experiment which yielded very similar values (see Table 3 and see Figure S 3 – Figure S 5 and Table S 6 for daily values). The reinforcement learning model revealed significant group differences in several parameters underlying choice behavior. Compared to healthy controls, the AUD group showed significantly lower values for learning rate *α* (*Z* = –2.71, *p* < .01) and goal-directedness *θ_Q_* (*t*(199) = –4.16, *p* < .001) while showing increased values for habit strength *θ_Rep_* (*t*(199) = 4.00, *p* < .001) and inhibition *θ_Inc_* (*t*(199) = 27.96, *p* < .001; compare Figure 4).

**Figure 4.**
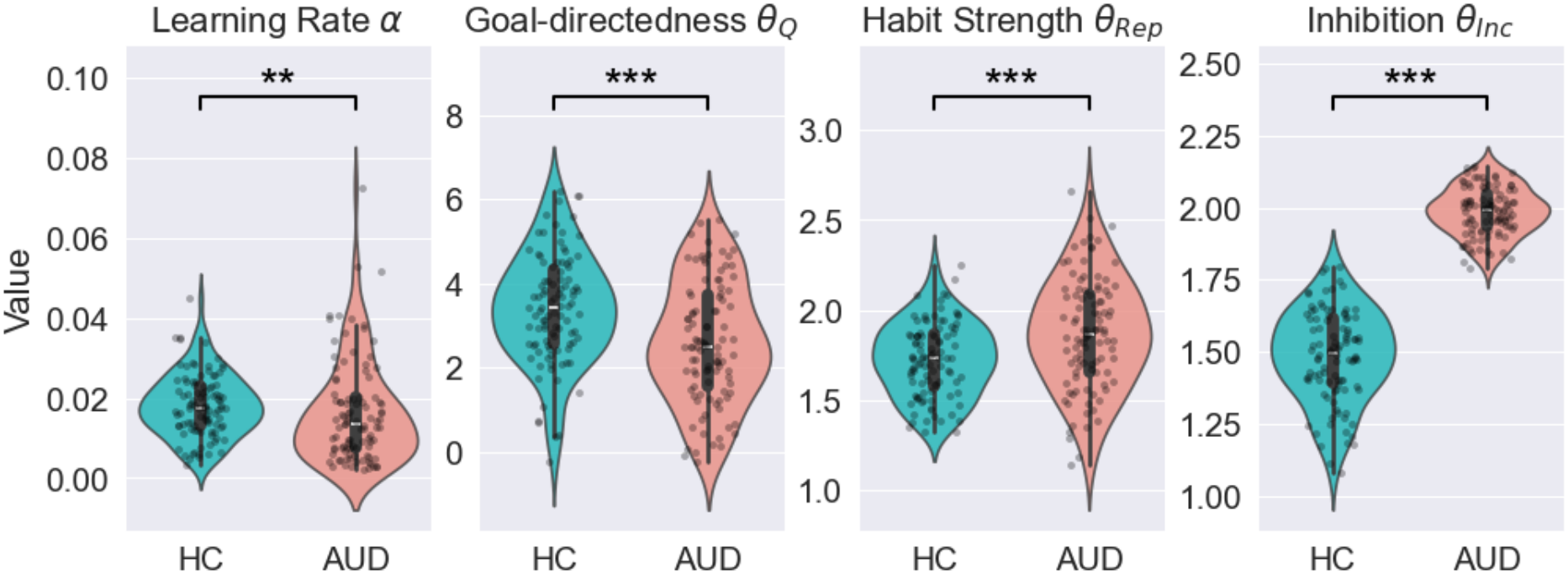
Violin– and scatterplots of inferred parameter values of the reinforcement learning model per group. The plots illustrate differences between patients with alcohol use disorder (AUD) and healthy controls (HC) in the four parameters of the reinforcement learning model of choice behavior in the Action Sequence Task. Learning rate α depicts the sensitivity of participants’ beliefs to reward feedback. Goal-directedness θ_Q_ describes how much participants based their choice on value-based computations. Habit strength θ_Rep_ represents the individual strength of the repetition bias, i.e. how much choices were influenced by the number of previously experienced corresponding stimulus sequence repetitions. Inhibition θ_Inc_ describes a differential suppression of the repetition bias in incongruent choice trials where it is in conflict with the goal-directed evaluation. Each scatter point represents an individual participant’s parameter estimate averaged across both experimental days. Statistical significance is indicated by asterisks: ** p < .01, *** p < .001.

The drift-diffusion model depicting choices and reaction times simultaneously on a more perceptual level also revealed group differences. The AUD group showed a lower drift rate *v* (*t*(199) = –4.85, *p* < .001). The increase in drift rate *v* in congruent trials did not differ between groups (*t*(199) = 0.38, *p* = .708). The decrease of drift rate *v* in the incongruent condition, was more pronounced in the HC group (*t*(187) = 2.99, *p* = .003). Concerning the bias parameter *z*, the HC group showed a lower baseline bias pointing more towards the suboptimal choice than the AUD group (*t*(199) = 2.78, *p* = .006). The increase in bias *z* in the congruent condition (towards the optimal choice) was more pronounced in the HC group (*t*(199) = –2.76, *p* =.006). The change in bias *z* relative to the random baseline in the incongruent condition did not differ significantly between groups (*Z* = –1.60, *p* = .111). The other parameters showed no significant group difference, i.e. neither for boundary *a* (*t*(199) = 0.29, *p* = .773), nor for the collapsing bound angle *θ* (*t*(199) = –0.68, *p* = .496) nor for the non-decision time *τ* (*t*(199) = 0.36, *p* = .721; compare Figure 5).

**Figure 5.**
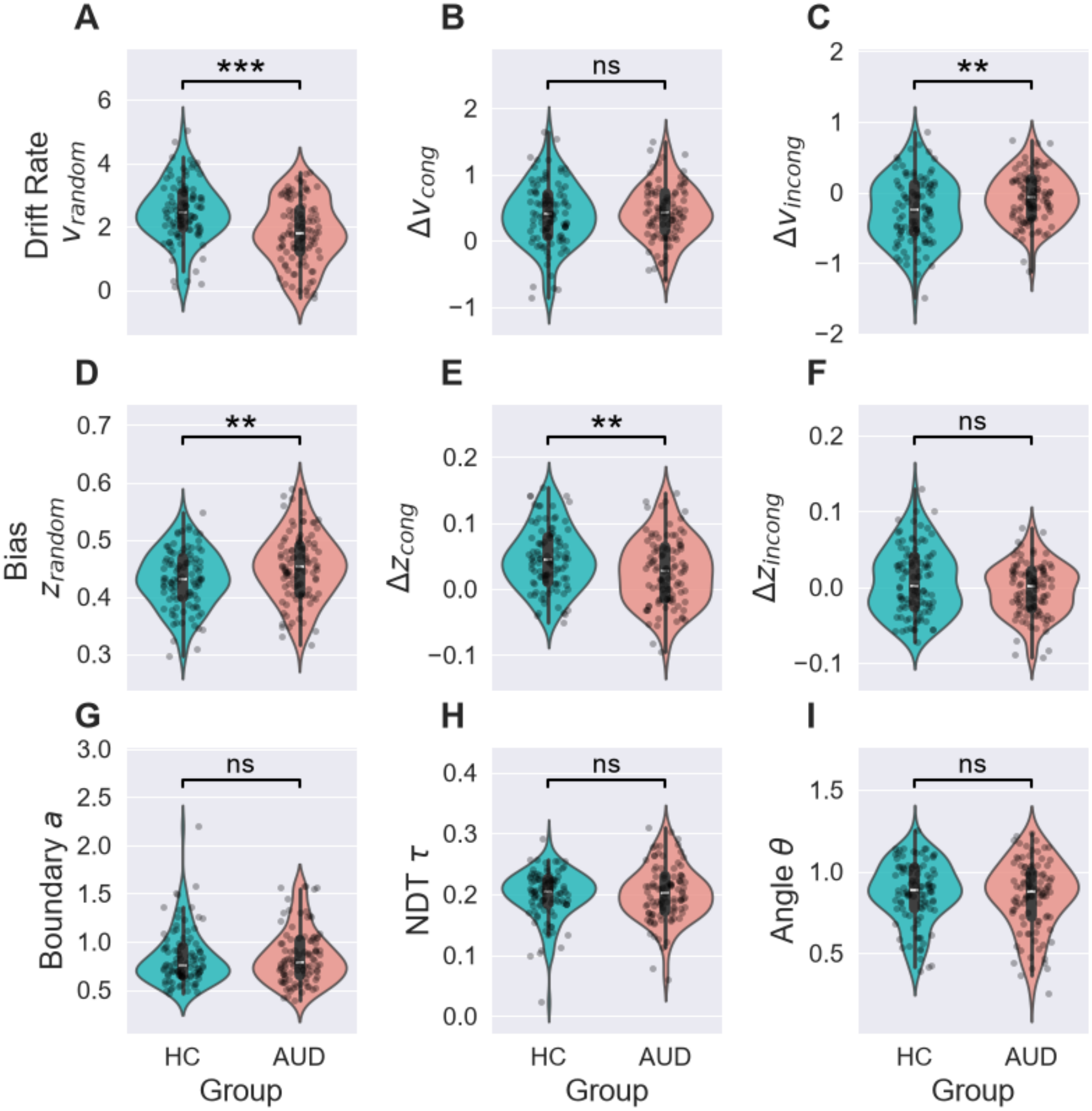
Violin– and scatterplots of inferred parameter values of the drift-diffusion model per group. The plots illustrate differences between patients with alcohol use disorder (AUD) and healthy controls (HC) in the parameters of the drift-diffusion model of choice behavior and reaction times in the Action Sequence Task. Overall, the model contained 9 parameters fitted per subject: **(A)** a mean driftrate during random block choice trials (v) together with **(B)** deviations from this value during congruent choice trials (Δv_Cong_) and **(C)** incongruent choice trials (Δv_Inc_), **(D)** a mean prior choice bias during random block choice trials (z) again with **(E)** deviances from this value during congruent choice trials (Δz_Cong_) and **(F)** incongruent choice trials (Δz_Inc_), **(G)** the decision boundary (a), **(H)** the non-decision time (τ) and **(I)** the angle of the collapsing boundary (θ). Each scatter point represents an individual participant’s parameter estimate averaged across both experimental days. Statistical significance is indicated by asterisks: ** p < .01, *** p < .001.

## DISCUSSION

In the present study, we investigated how repetition-driven habitual action sequences interact with goal-directed decision-making under time pressure in recently detoxified patients with alcohol use disorder (AUD) compared to healthy controls (HC). Using our previously established experimental and modeling setup (Wagner et al., 2026), we obtained a nuanced dissociation between observed behavioral indices and latent cognitive mechanisms.

Behaviorally, AUD patients showed overall longer reaction times, higher error rates, and lower optimal choice rates in the Action Sequence Task (AST). These readouts were also associated with general cognitive performance in processing speed and partly in working memory, which was also reduced in AUD. These may partly reflect cognitive decline due to the neurotoxic effects of long-term heavy alcohol consumption (Stavro et al., 2013). The habitual action sequence in the AST was successfully learned by the participants as indicated by faster responses and fewer errors, but neither of these readouts indicated altered habit learning in AUD. During binary choice trials, this sequence interfered with the goal-directed task such that choices were less optimal when the response dictated by the habit was incongruent with the response instructed by the task goal, and more optimal when they were congruent. Reaction times were globally faster in repeating blocks and this was more pronounced in the congruent compared to the incongruent condition. However, no significant group differences in these reaction time effects were found in the linear mixed effects analyses. Consistent group differences in interference emerged only for choice optimality, where AUD patients showed a smaller reduction during incongruent choice trials. Thus, our hypothesis of stronger habit interference in AUD patients was not supported at the behavioral level, raising the question of whether opposing latent mechanisms may have masked the hypothesized effect. This absence of heightened behavioral habit interference aligns with the mixed human literature, where behavioral paradigms have frequently failed to demonstrate a consistent habitual bias in AUD (Hogarth, 2020; van Timmeren et al., 2020), or where apparent group differences were largely accounted for by general deficits in processing speed (Sebold et al., 2014). Together, these findings underscore that summary behavioral readouts often lack the resolution to disentangle opposing latent control processes (Doñamayor et al., 2022; Wagner et al., 2026).

Modeling choices with a reinforcement learning model which precisely distinguishes a value-based from a repetition-based controller (Wagner et al., 2026) revealed for AUD patients both a significantly lower weight of goal-directed value computations and a stronger influence of the repetition-based habit bias, accompanied by a lower learning rate for updating reward contingencies. While lower goal-directedness in AUD has already been shown in some studies using the two-step task (Giannone et al., 2024), the stronger habit bias in the present study is, to our knowledge, the first indication of a stronger reliance on repetition-based learning in human subjects with AUD as proposed by theory (Everitt & Robbins, 2016) and animal studies (Giannone et al., 2024). Lower goal-directedness may be an important contributor to lower performance in the task in the AUD group. However, direct comparison of group differences across model parameters should be interpreted with caution because the scales do not map linearly to behavioral outcomes.

The dissociation between reduced goal-directed control and elevated repetition-based bias helps resolve mixed findings in prior AUD studies. While it aligns with Sjoerds et al. (2013), who found reduced sensitivity to outcome devaluation in AUD patients, their finding may reflect poor explicit contingency knowledge rather than stronger habits (Hogarth, 2020). Our model, however, avoids this confound by isolating a value-free repetition bias during choice trials while sequence learning in single-target trials remained intact. Conversely, van Timmeren et al. (2020) found intact devaluation sensitivity in abstinent AUD patients. This difference potentially reflects task demands, as their paradigm allowed self-paced responding, whereas the AST enforces a strict 700 ms response time limit that exposes latent control deficits (Hardwick et al., 2019). Finally, computational modeling of the two-step task found no increase in model-free control in AUD (Doñamayor et al., 2022; Giannone et al., 2024). This might be attributable to how habits are operationalized: standard model-free parameters capture reward-driven value caching, whereas value-free action repetition assessed in heavily practiced motor sequences with strict time pressure may be more sensitive to habitual biases (Hardwick et al., 2019; Wagner et al., 2026). Consistent with this distinction, our increased repetition-based habitual bias aligns with recent two-step task evidence of higher value-free choice perseveration in AUD (Kwon et al., 2024) and extends it to sequential motor routines.

In addition to the mentioned effects, AUD patients also displayed substantially higher values for the conflict-triggered inhibition parameter, which selectively suppresses the influence of the habitual sequence when the two controllers oppose one another in incongruent trials. This inhibition may partially compensate for the interference of the habit in these trials and thereby account for the smaller reduction of choice optimality in AUD patients. Such upregulated habit suppression could reflect a compensatory control mechanism, potentially prompted by higher error rates and more frequent negative feedback during the task. This interpretation converges with neuroimaging and electrophysiological evidence in AUD and heavy drinking showing compensatory hyperactivation of prefrontal and frontoparietal networks during response inhibition, executive control, and goal-directed decision-making, allowing individuals to preserve task accuracy despite underlying neural or cognitive impairments (Kwon et al., 2024; López-Caneda et al., 2012; Pfefferbaum et al., 2001). The marked group difference in conflict-triggered inhibition may also reflect the clinical context of our sample. Because the patients were recently detoxified in an inpatient setting centered on monitoring and overriding automated impulses and reflecting recent relapse events, heightened vigilance toward task errors and response conflict may have promoted a consistently cautious control strategy across the patient group.

To move beyond choice probabilities and examine the temporal process of decision formation, we applied a collapsing-bounds drift-diffusion model jointly to choices and reaction times (Forstmann et al., 2016; Wagner et al., 2026). In the random condition, in which the habit was not interfering, AUD patients showed a pronounced reduction in baseline drift rate, whereas non-decision time, boundary separation, and collapsing-boundary angle did not differ between groups. These findings do not suggest that in this task, patients’ slower reaction times and lower choice optimality stemmed from peripheral sensory-motor slowing or an altered speed–accuracy threshold under time pressure. Rather, the pattern of DDM parameter estimates suggests less efficient accumulation of goal-directed value evidence in patients with AUD, which aligns closely with their lower goal-directedness in the reinforcement learning model and reduced processing speed and working memory capacity. The a priori starting bias was for both groups slightly moved toward the suboptimal choice which was more prominent in the control group. As there was no theoretical reason for an a priori bias in the random condition and the starting point bias is known to be susceptible to fast suboptimal choices (Ratcliff & McKoon, 2008) and often correlates negatively with the drift rate which was also the case in the present study (see Figure S 8), this likely reflects a technical estimation artifact. Future studies jointly modeling DDM parameters as trial-by-trial functions of RL variables (Fontanesi et al., 2019; Wagner et al., 2022) may yield more precise parameter estimates.

The effect of the habit conditions on the drift rate and bias, however, yielded additional insights. Healthy controls exhibited a significantly larger positive shift in starting point bias during congruent choice trials than AUD patients. Thus, although AUD patients acquired the motor sequence normally in single-target trials and had a higher choice-level repetition bias parameter, they seemed to be less effective at proactively translating sequence predictions into an anticipatory motor bias toward high-reward targets. In cognitive control terms, proactive control requires maintaining and integrating predictive sequential context with explicit task goals ahead of stimulus onset (Wagner et al., 2026). Reduced working memory capacity and lower processing speed in the AUD group may have constrained this anticipatory integration. Conversely, during incongruent choice trials, healthy controls showed a steeper decline in drift rate than AUD patients, reflecting a stronger influence of the learned habit during the information accumulation process. In AUD patients, whose baseline drift rate during random trials was already substantially reduced, stronger reactive inhibition of the habit as indexed by the reinforcement learning model may have contributed to the smaller reduction in drift rate during incongruent trials.

Taken together, the reinforcement learning and drift-diffusion models converge on a consistent account of action control in AUD. Patients showed reduced value-based control, with lower sensitivity to value-based differences and slower evidence accumulation toward the high-reward target and a stronger repetition-based habit tendency that was, however, suppressed more strongly when it conflicted with the goal. Consistent with core arguments in computational psychiatry (Huys et al., 2016; Montague et al., 2012), these generative models uncovered group differences that were largely masked in aggregated behavioral difference scores. First, by using more of the available data including outcomes, trial-by-trial choices and full reaction-time distributions, computational modeling achieves substantially higher statistical sensitivity (Haines et al., 2025). Second, by implementing neuroscientifically established mechanisms, formal modeling can help disentangle latent processes and their temporal dynamics that otherwise can offset each other at the behavioral surface, thereby increasing the validity of the readouts.

### Limitations and Future Directions

Several limitations of the present study should be noted. First, the cross-sectional observational study design does not permit causal inferences, and experimental control over pre-existing group differences was limited. In particular, lower educational attainment and employment rates, psychoactive medication administered during inpatient detoxification, and clinical comorbidities permitted under the inclusion criteria, such as tobacco use disorder and ADHD symptoms, represent potential confounders that cannot be fully separated from alcohol-specific effects. In addition, the AUD sample exhibited heterogeneity in pre-admission drinking trajectories, ranging from continuous, long-term heavy alcohol consumption to alternating periods of abstinence and acute relapse episodes, which may introduce inter-individual variability in neurocognitive status and habitual responding. Future longitudinal studies tracking AUD patients across prolonged abstinence will inherently control for time-invariant confounders and baseline heterogeneity within subjects, while measuring within-subject trajectories to disentangle time-varying variables (e.g., substance use, medication, and employment status) from changes in task readouts and model parameters. Such designs may clarify whether the computational markers reflect premorbid vulnerability, state-dependent fluctuations, or recovery trajectories. Second, the AST induces habits through repetition of motor sequences to examine how they interact with value sensitivity. It does not assess habits cued by alcohol-related stimuli. The results thus concern a general propensity for repetition-based habits, value sensitivity and their control in the face of conflict, not the compulsive drinking that characterizes AUD. Third, the RL and DDM models were estimated separately and drift rates did not depend on trial-wise value differences. A joint RL-DDM in which these value differences drive the drift rate (Fontanesi et al., 2019; Wagner et al., 2022) would improve parameter precision.

### Conclusion

In conclusion, by combining a repetition-based habit-interference paradigm with reinforcement learning and drift-diffusion modeling, the present study reveals latent alterations in action control in recently detoxified patients with AUD that remain hidden in standard behavioral indices. Patients showed weaker value-based control and an elevated repetition-driven habit that was, however, suppressed more strongly when it conflicted with the goal. AUD was therefore not associated with a simple shift toward habitual control, but rather with an altered balance between habit and goal-directed control. By disentangling repetition-driven automaticity from goal-directed, proactive and reactive control dynamics, this computational phenotyping approach offers a mechanistic framework for understanding altered behavioral control in alcohol use disorder.

## AUTHOR CONTRIBUTION STATEMENT

All authors conceptualized the study design. M.N.S., S.S., and S.K. supervised the study, while J.P. supervised patient recruitment and clinical assessments. B.J.W supervised computational modeling. J.S. implemented the study, and J.S. and A.P. conducted the assessments. B.J.W. contributed analytical tools and software for computational modeling. B.J.W. and J.S. performed the computational modeling. All authors discussed results. J.S. managed and analyzed the data, designed the plots, and wrote the original draft of the manuscript. All authors reviewed and approved the final manuscript.

## COMPETING INTERESTS

The authors declare no competing interests.

## DATA AVAILABILITY

The data of this study along with the code and scripts necessary to perform the parameter inference and statistical analyses are available in the actionsequence_aud Github repository, https://github.com/jeffensen/actionsequence_aud.

## Funding

This research was funded by the German Research Foundation (Deutsche Forschungsgemeinschaft, DFG project numbers 178833530 (SFB 940), 402170461 (TRR 265), 454245598 (IRTG 2773), and 521379614 (TRR 393)). BJW is a postdoctoral fellow supported by an Alexander von Humboldt Professorship awarded to Peter Dayan (Max-Planck-Institute for Biological Cybernetics, Tübingen).

## SUPPLEMENTARY MATERIAL

**Figure S1.**
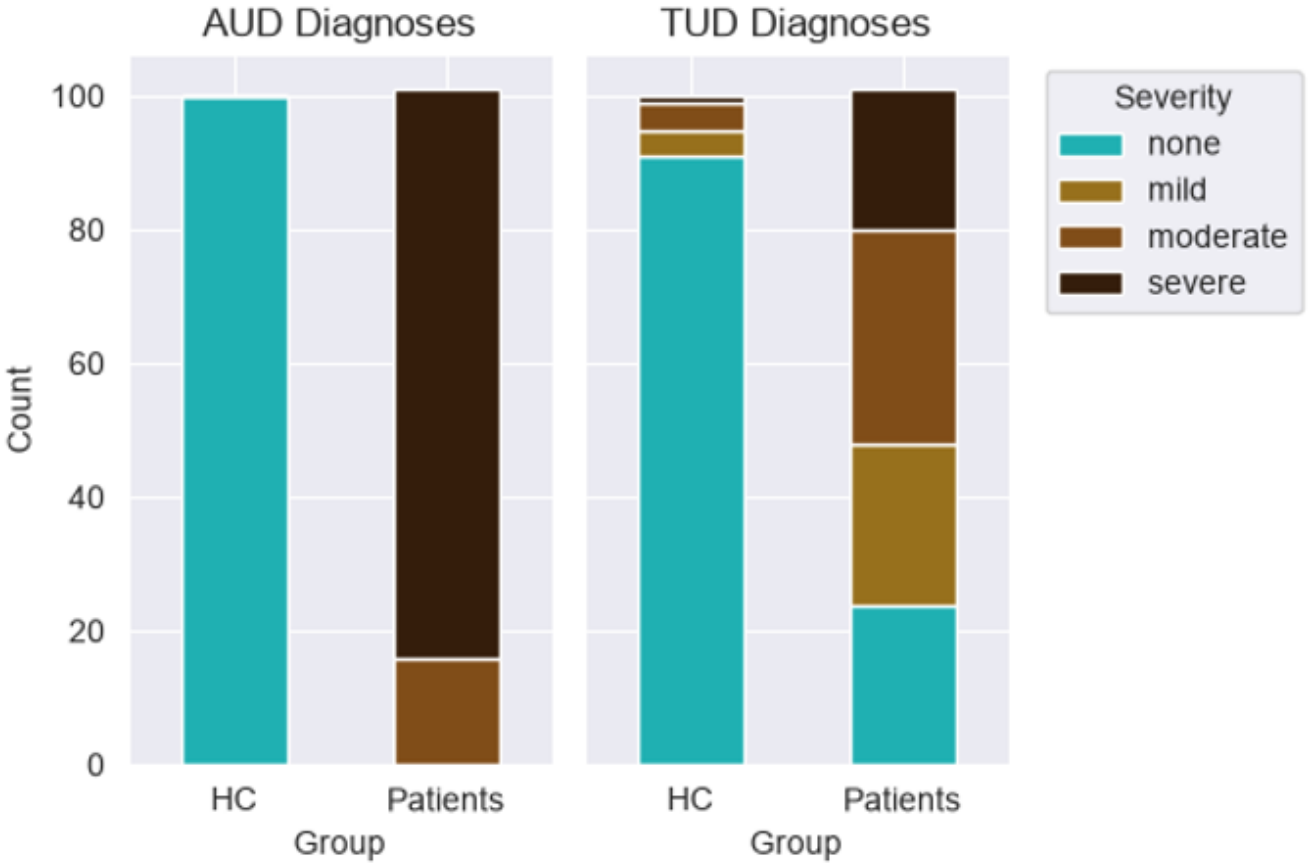
Distribution of Severity of Substance Use Disorder Diagnoses. The plots show the count of subjects for each severity level of alcohol use disorder (AUD, left) and tobacco use disorder (TUD, right) for the healthy control group (HC, n=100) in comparison to the patient group with AUD (n=101).

**Figure S2.**
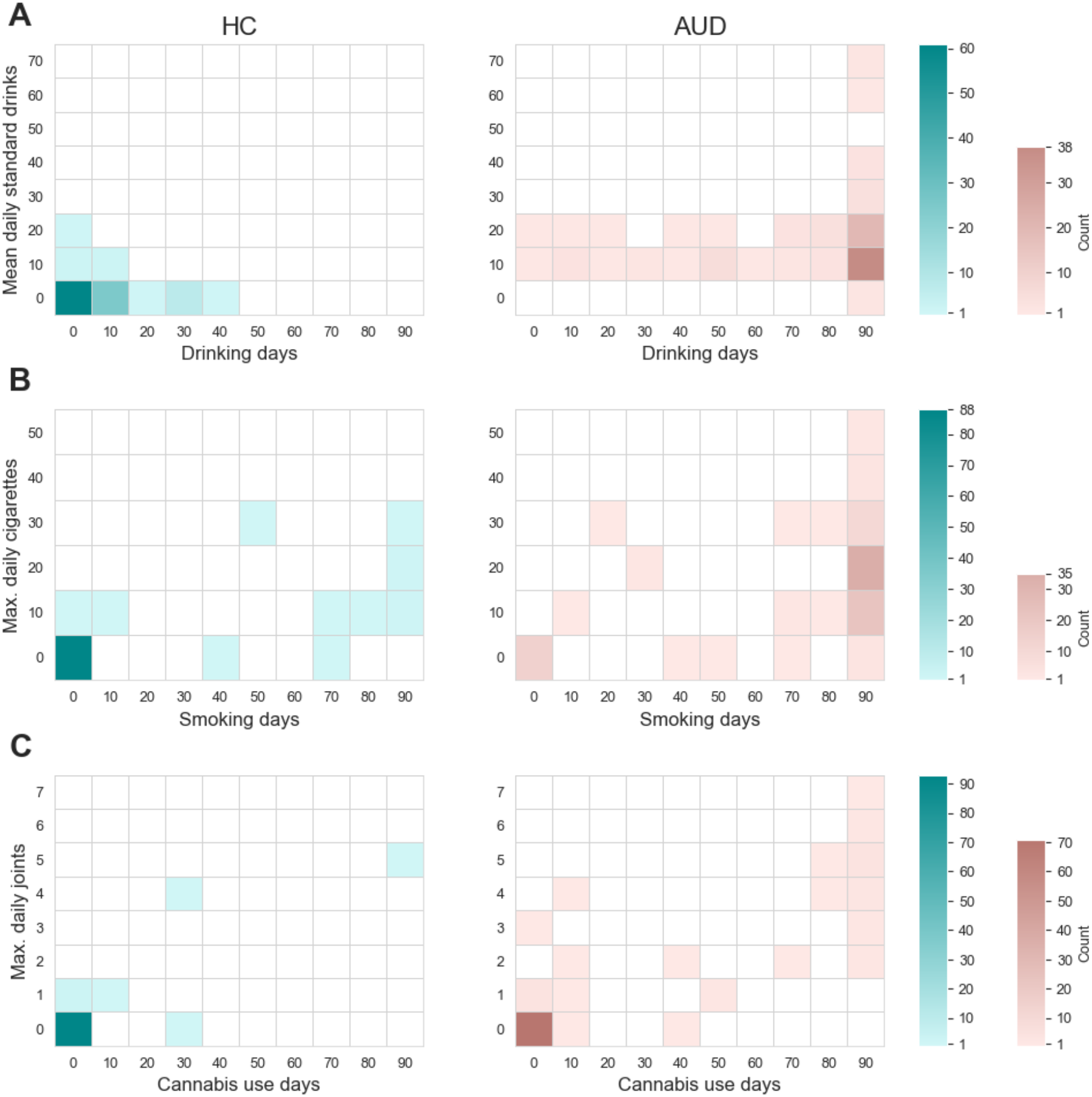
Legal Substance Use: 3-Month Quantity-Frequency Distribution. The plots show the count of subjects for each bin of substance use days and substance use quantity per day of use over the last 3 months with healthy controls (HC) being depicted in the left column and patients with alcohol use disorder (AUD) being shown in the right column. Quantity-frequency profile counts are shown for alcohol **(A)**, tobacco **(B)** and cannabis **(C)**. Quantity data for alcohol (A, right) contains some medically implausible values of more than 50 standard drinks consumed daily on average over 3 months which could not be clarified and has to be interpreted with caution. Low values of drinking days here are patients with longer periods of abstinence during last 3 months before restarting detoxification treatment due to relapse.

**Table S1.** Group Comparison of Error Rates of Action Sequence Task.

|  | HC<br>(*N* = 100) | Patients<br>(*N* = 101) | *t* | *p* |
|---|---|---|---|---|
| *Dual-target trials* |  |  |  |  |
| ER [%] | 4.8 (4.6) | 8.4 (7.0) | 4.32 | **<.001** |
| ΔER cong-incong [%] | -1.4 (2.5) | -1.2 (2.9) | 0.52 | .607 |
| ΔER cong-rand [%] | -1.3 (2.4) | -1.5 (3.1) | -0.61 | .545 |
| ΔER incong-rand [%] | 0.1 (2.2) | -0.3 (2.7) | -1.23 | .221 |

***Note.*** *Descriptive statistics are formatted as: Mean (Standard Deviation).*
*ER = error rate; Δ = difference in outcome between choice trial types.*

**Table S2.** Estimates of Linear Mixed Effects Model for Reaction Times [ms] in STTs.

|  | *b* | *SE b* | *95%CI* |  | *p* | *η* | *SE η* |
|  |  |  | *LL* | *UL* |  |  |  |
|---|---|---|---|---|---|---|---|
| intercept | 411.80 | 4.72 | 402.54 | 421.06 | **< .001** | 2135.94 | 13.63 |
| blocktype<sup>a</sup> | -11.72 | 1.38 | -14.41 | -9.02 | **< .001** | - | - |
| group<sup>b</sup> | 20.81 | 6.66 | 7.75 | 33.87 | **.002** | - | - |
| day | -23.15 | 1.85 | -26.78 | -19.52 | **< .001** | 154.44 | 1.55 |
| day x blocktype | -2.50 | 1.94 | -6.31 | 1.31 | .199 | - | - |
| group x blocktype | 1.40 | 1.94 | -2.40 | 5.20 | .470 | - | - |
| group x day | 1.21 | 2.61 | -3.92 | 6.33 | .644 | - | - |
| group x day x blocktype | 0.55 | 2.74 | -4.82 | 5.93 | .840 | - | - |

***Note.*** *STTs = single-target trials; b = fixed effect parameter; η = random effect parameter with variation by participant; SE = standard error; LL and UL denote the lower and upper limits of the confidence interval (CI), respectively.*
*<sup>a</sup> the blocktype variable was coded 0 / 1 for random / sequential.*
*<sup>b</sup> the group variable was coded 0 / 1 for HC / AUD participants.*

**Table S3.** Estimates of Linear Mixed Effects Model for Error Rates [%] in STTs.

|  | *b* | *SE b* | *95%CI* |  | *p* | *η* | *SE η* |
|  |  |  | *LL* | *UL* |  |  |  |
|---|---|---|---|---|---|---|---|
| intercept | 6.84 | 0.79 | 5.29 | 8.39 | **< .001** | 60.06 | 2.42 |
| blocktype<sup>a</sup> | -0.63 | 0.22 | -1.06 | -0.21 | **.004** | - | - |
| group<sup>b</sup> | 5.09 | 1.11 | 2.90 | 7.27 | **< .001** | - | - |
| day | -2.40 | 0.49 | -3.36 | -1.43 | **< .001** | 19.73 | 0.87 |
| day x blocktype | -0.09 | 0.31 | -0.69 | 0.52 | .778 | - | - |
| group x blocktype | -0.51 | 0.31 | -1.11 | 0.10 | .100 | - | - |
| group x day | -2.91 | 0.70 | -4.28 | -1.54 | **< .001** | - | - |
| group x day x blocktype | 0.57 | 0.43 | -0.28 | 1.42 | .188 | - | - |

***Note.*** *STTs = single-target trials; b = fixed effect parameter; η = random effect parameter with variation by participant; SE = standard error; LL and UL denote the lower and upper limits of the confidence interval (CI), respectively.*
*<sup>a</sup> the blocktype variable was coded 0 / 1 for random / sequential.*
*<sup>b</sup> the group variable was coded 0 / 1 for HC / AUD participants.*

**Table S4.**
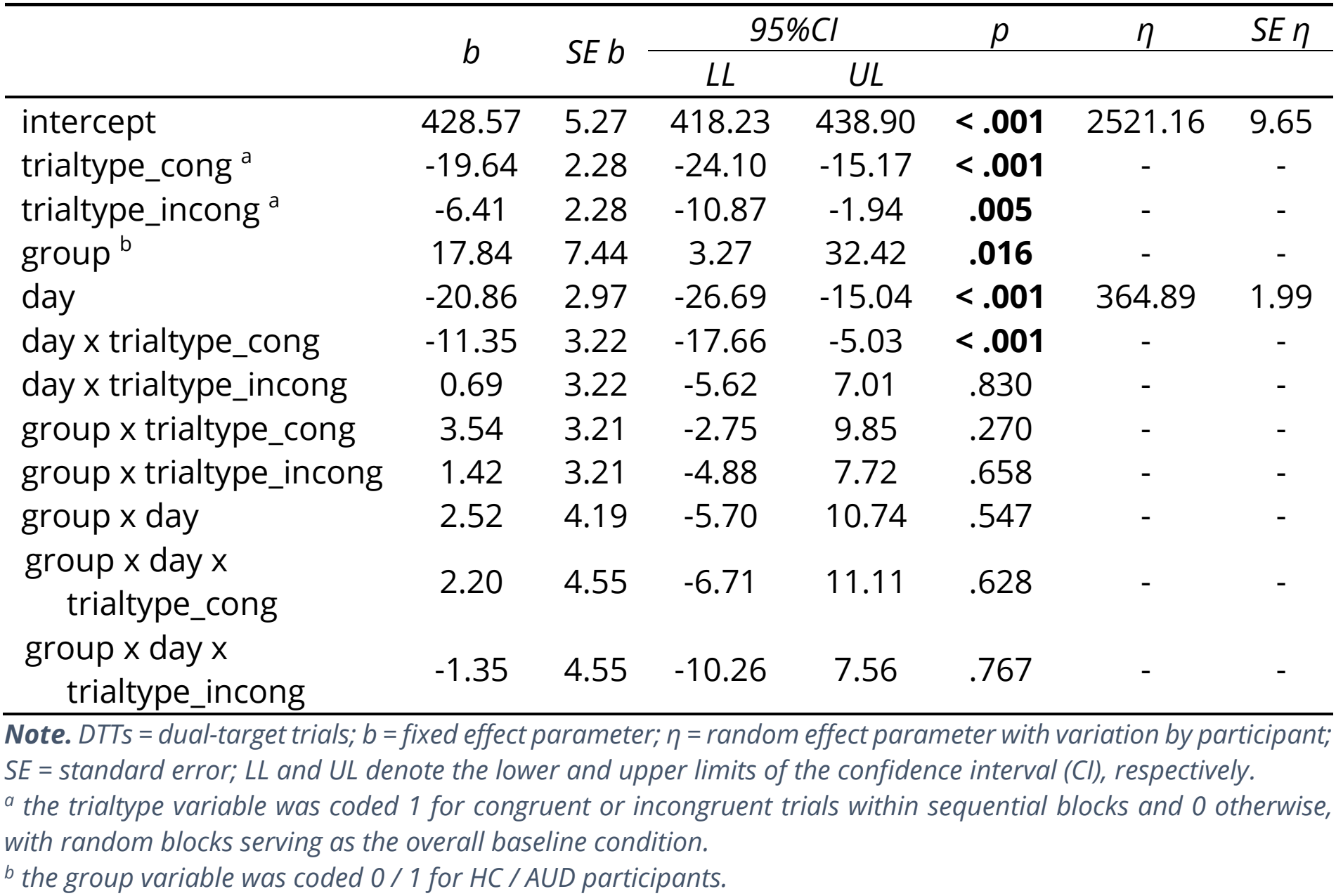
Estimates of Linear Mixed Effects Model for Reaction Times [ms] in DTTs.

|  | *b* | *SE b* | *95%CI* |  | *p* | *η* | *SE η* |
|  |  |  | *LL* | *UL* |  |  |  |
|---|---|---|---|---|---|---|---|
| intercept | 428.57 | 5.27 | 418.23 | 438.90 | **< .001** | 2521.16 | 9.65 |
| trialtype_cong<sup>a</sup> | -19.64 | 2.28 | -24.10 | -15.17 | **< .001** | - | - |
| trialtype_incong<sup>a</sup> | -6.41 | 2.28 | -10.87 | -1.94 | **.005** | - | - |
| group<sup>b</sup> | 17.84 | 7.44 | 3.27 | 32.42 | **.016** | - | - |
| day | -20.86 | 2.97 | -26.69 | -15.04 | **< .001** | 364.89 | 1.99 |
| day x trialtype_cong | -11.35 | 3.22 | -17.66 | -5.03 | **< .001** | - | - |
| day x trialtype_incong | 0.69 | 3.22 | -5.62 | 7.01 | .830 | - | - |
| group x trialtype_cong | 3.54 | 3.21 | -2.75 | 9.85 | .270 | - | - |
| group x trialtype_incong | 1.42 | 3.21 | -4.88 | 7.72 | .658 | - | - |
| group x day | 2.52 | 4.19 | -5.70 | 10.74 | .547 | - | - |
| group x day x trialtype_cong | 2.20 | 4.55 | -6.71 | 11.11 | .628 | - | - |
| group x day x trialtype_incong | -1.35 | 4.55 | -10.26 | 7.56 | .767 | - | - |

***Note.*** *DTTs = dual-target trials; b = fixed effect parameter; η = random effect parameter with variation by participant; SE = standard error; LL and UL denote the lower and upper limits of the confidence interval (CI), respectively.*
*<sup>a</sup> the trialtype variable was coded 1 for congruent or incongruent trials within sequential blocks and 0 otherwise, with random blocks serving as the overall baseline condition.*
*<sup>b</sup> the group variable was coded 0 / 1 for HC / AUD participants.*

**Table S5.** Estimates of Linear Mixed Effects Model for Optimal Choices [%] in DTTs.

|  | *b* | *SE b* | *95%CI* |  | *p* | *η* | *SE η* |
|  |  |  | *LL* | *UL* |  |  |  |
|---|---|---|---|---|---|---|---|
| intercept | 85.26 | 1.11 | 83.09 | 87.43 | **< .001** | 103.00 | 1.48 |
| trialtype_cong<sup>a</sup> | 5.15 | 0.62 | 3.93 | 6.37 | **< .001** | - | - |
| trialtype_incong<sup>a</sup> | -3.40 | 0.62 | -4.62 | -2.18 | **< .001** | - | - |
| group<sup>b</sup> | -7.67 | 1.56 | -10.73 | -4.61 | **< .001** | - | - |
| day | 3.24 | 0.75 | 1.77 | 4.71 | **< .001** | 17.28 | 0.41 |
| day x trialtype_cong | -0.18 | 0.88 | -1.91 | 1.55 | .835 | - | - |
| day x trialtype_incong | -1.81 | 0.88 | -3.54 | -0.08 | **.040** | - | - |
| group x trialtype_cong | 0.38 | 0.88 | -1.35 | 2.10 | .668 | - | - |
| group x trialtype_incong | 2.10 | 0.88 | 0.37 | 3.82 | **.017** | - | - |
| group x day | 0.61 | 1.06 | -1.47 | 2.68 | .566 | - | - |
| group x day x trialtype_cong | 0.67 | 1.25 | -1.77 | 3.11 | .593 | - | - |
| group x day x trialtype_incong | -0.82 | 1.25 | -3.26 | 1.62 | .511 | - | - |

***Note.*** *DTTs = dual-target trials; b = fixed effect parameter; η = random effect parameter with variation by participant; SE = standard error; LL and UL denote the lower and upper limits of the confidence interval (CI), respectively.*
*<sup>a</sup> the trialtype variable was coded 1 for congruent or incongruent trials within sequential blocks and 0 otherwise, with random blocks serving as the overall baseline condition.*
*<sup>b</sup> the group variable was coded 0 / 1 for HC / AUD participants.*

**Figure S3.**
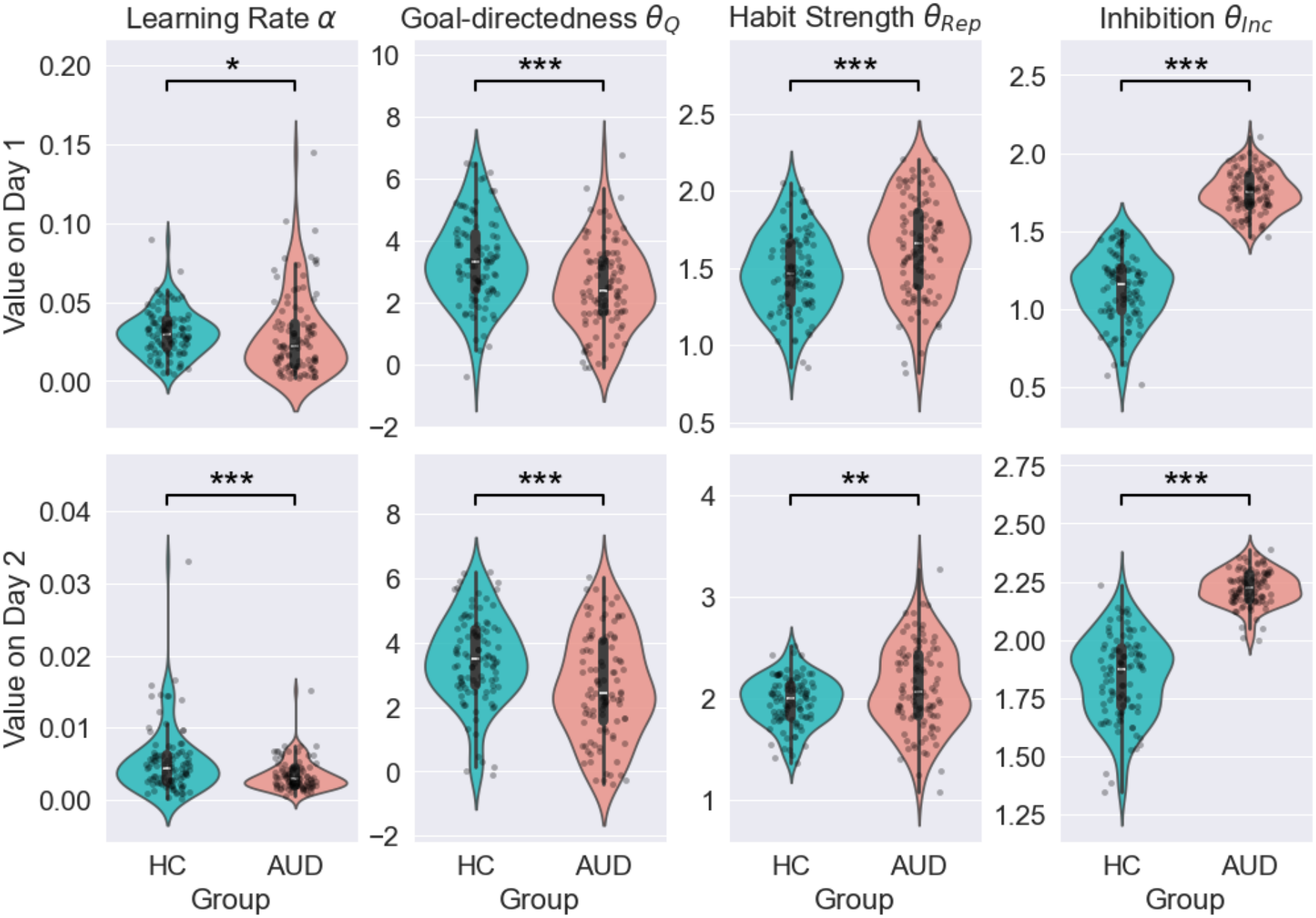
Violin– and scatterplots of inferred parameter values of the reinforcement learning model per group and day. The plots illustrate differences between patients with alcohol use disorder (AUD) and healthy controls (HC) in the four parameters of the reinforcement learning model of choice behavior in the Action Sequence Task separate for day 1 (top) and day 2 (bottom). Learning rate α depicts the sensitivity of participants’ beliefs to reward feedback. Goal-directedness θ_Q_ describes how much participants based their choice on value-based computations. Habit strength θ_Rep_ represents the individual strength of the repetition bias, i.e. how much choices were influenced by the number of previously experienced corresponding stimulus sequence repetitions. Inhibition θ_Inc_ describes a differential suppression of the repetition bias in incongruent choice trials where it is in conflict with the goal-directed evaluation.

**Figure S4.**
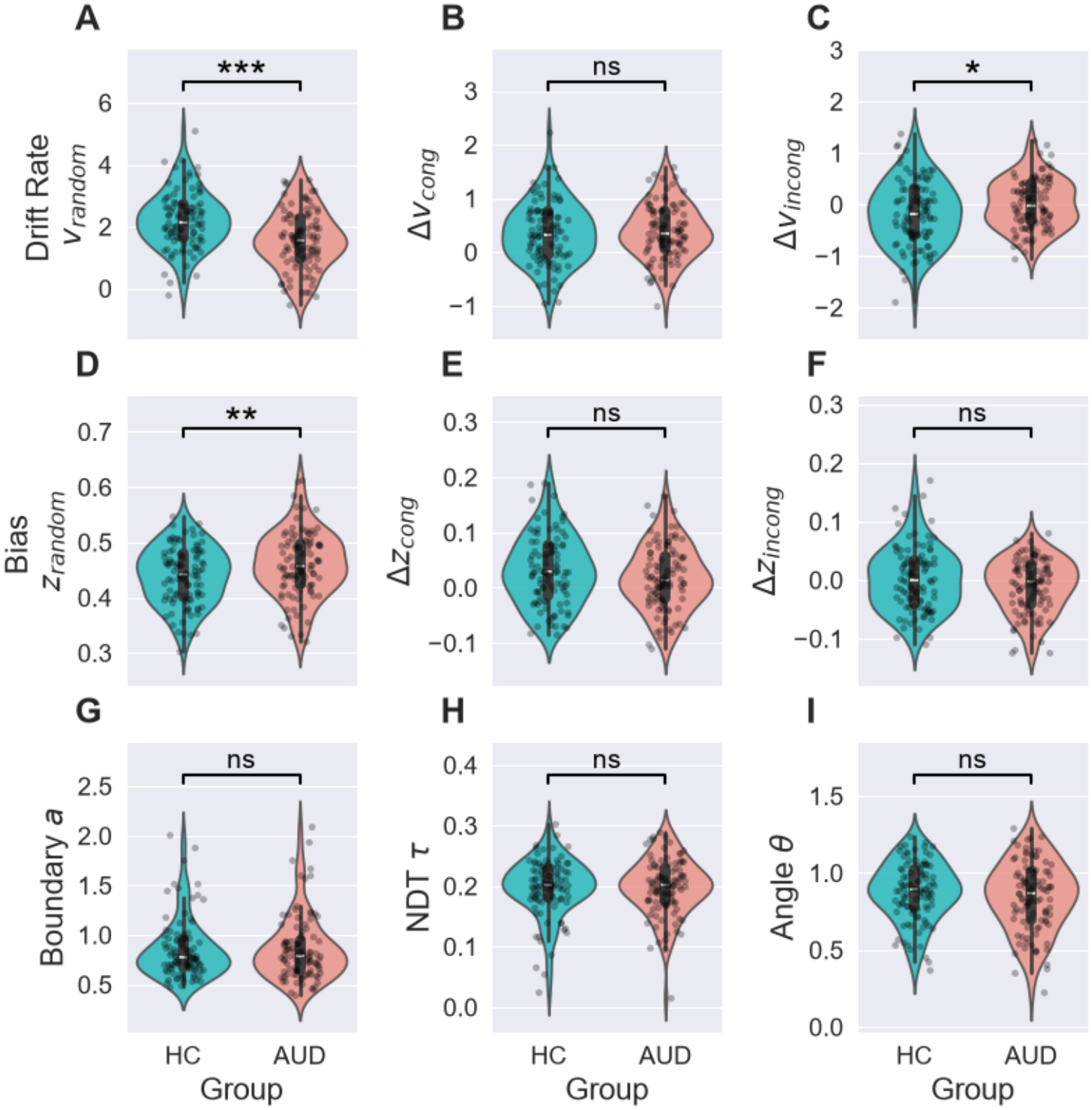
Violin– and scatterplots of fitted parameter values of the collapsing bounds drift-diffusion model for day 1. The model was fit to the reaction times during the first part (day 1) of the Action Sequence Task, separately for each subject. The plots compare healthy controls (blue) and patients with AUD (red). Overall, the model contained 9 parameters fitted per subject: **(A)** a mean driftrate during random block choice trials (v) together with **(B)** deviances from this value during congruent choice trials (Δv_Cong_) and **(C)** incongruent choice trials (Δv_Inc_), **(D)** a mean prior choice bias during random block choice trials (z) again with **(E)** deviances from this value during congruent choice trials (Δz_Cong_) and **(F)** incongruent choice trials (Δz_Inc_), **(G)** the decision boundary (a), **(H)** the non-decision time (τ) and **(I)** the angle of the collapsing boundary (θ).

**Figure S5.**
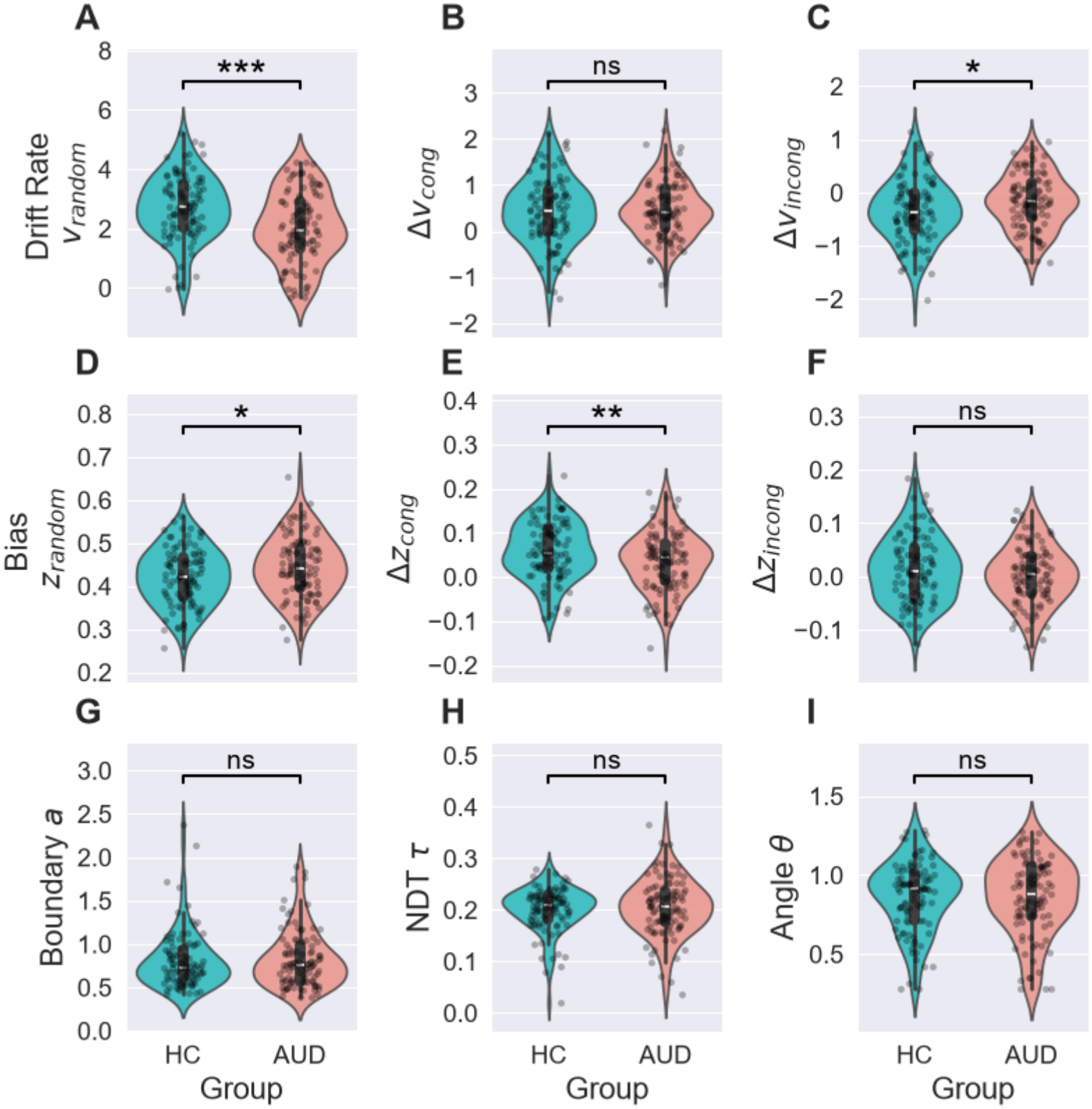
Violin– and scatterplots of fitted parameter values of the collapsing bounds drift-diffusion model for day 2. The model was fit to the reaction times during the second part (day 2) of the Action Sequence Task, separately for each subject. The plots compare healthy controls (blue) and patients with AUD (red). Overall, the model contained 9 parameters fitted per subject: **(A)** a mean driftrate during random block choice trials (v) together with **(B)** deviances from this value during congruent choice trials (Δv_Cong_) and **(C)** incongruent choice trials (Δv_Inc_), **(D)** a mean prior choice bias during random block choice trials (z Rand) again with **(E)** deviances from this value during congruent choice trials (Δz_Cong_) and **(F)** incongruent choice trials (Δz_Inc_), **(G)** the decision boundary (a), **(H)** the non-decision time (NDT τ) and **(I)** the angle of the collapsing boundary (θ).

**Table S6.** Group Comparison of Drift-Diffusion Model Parameters.

|  | HC<br>(*N* = 100) | Patients<br>(*N* = 101) | *t* | *p* |
|---|---|---|---|---|
| **Day 1** |  |  |  |  |
| Drift Rate *v* |  |  |  |  |
| *v<sub>Random</sub>* | 2.23 (0.91) | 1.57 (0.93) | -5.03 | **<.001** |
| *Δv<sub>Cong</sub>* | 0.36 (0.57) | 0.39 (0.50) | 0.33 | .743 |
| *Δv<sub>Incong</sub>* | -0.16 (0.63) | 0.02 (0.48) | 2.24 | **.026** |
| Bias *z* |  |  |  |  |
| *z<sub>Random</sub>* | 0.44 (0.05) | 0.46 (0.06) | 2.66 | **.008** |
| *Δz<sub>Cong</sub>* | 0.03 (0.06) | 0.02 (0.06) | -1.60 | .111 |
| *Δz<sub>Incong</sub>* | 0.00 (0.05) | -0.01 (0.05) | -1.71 | .089 |
| Boundary *a* | 0.86 (0.30) | 0.86 (0.32) | 0.14 | .890 |
| NDT *t* | 0.20 (0.05) | 0.20 (0.05) | 0.01 | .992 |
| Angle *θ* | 0.88 (0.19) | 0.85 (0.22) | -1.18 | .239 |
| **Day 2** |  |  |  |  |
| Drift Rate *v* |  |  |  |  |
| *v<sub>Random</sub>* | 2.74 (1.08) | 2.05 (1.19) | -4.27 | **<.001** |
| *Δv<sub>Cong</sub>* | 0.45 (0.71) | 0.47 (0.59) | 0.24 | .808 |
| *Δv<sub>Incong</sub>* | -0.33 (0.59) | -0.16 (0.52) | 2.18 | **.031** |
| Bias *z* |  |  |  |  |
| *z<sub>Random</sub>* | 0.42 (0.07) | 0.44 (0.07) | 2.32 | **.021** |
| *Δz<sub>Cong</sub>* | 0.06 (0.06) | 0.04 (0.07) | -2.67 | **.008** |
| *Δz<sub>Incong</sub>* | 0.01 (0.06) | 0.00 (0.05) | -1.37 | .173 |
| Boundary *a* | 0.81 (0.33) | 0.83 (0.33) | 0.37 | .714 |
| NDT *t* | 0.20 (0.04) | 0.21 (0.06) | 0.61 | .545 |
| Angle *θ* | 0.87 (0.22) | 0.86 (0.24) | -0.12 | .901 |

***Note.*** *Descriptive statistics are formatted as: Mean (Standard Deviation).*
*NDT = non-decision time; Δ = deviance of parameters value in congruent or incongruent trials compared to baseline value in random trials.*
*<sup>a</sup> Z-statistic and corresponding asymptotic p-value: because of non-normality, a non-parametric Mann-Whitney-U test was performed which yielded different results.*

**Figure S6.**
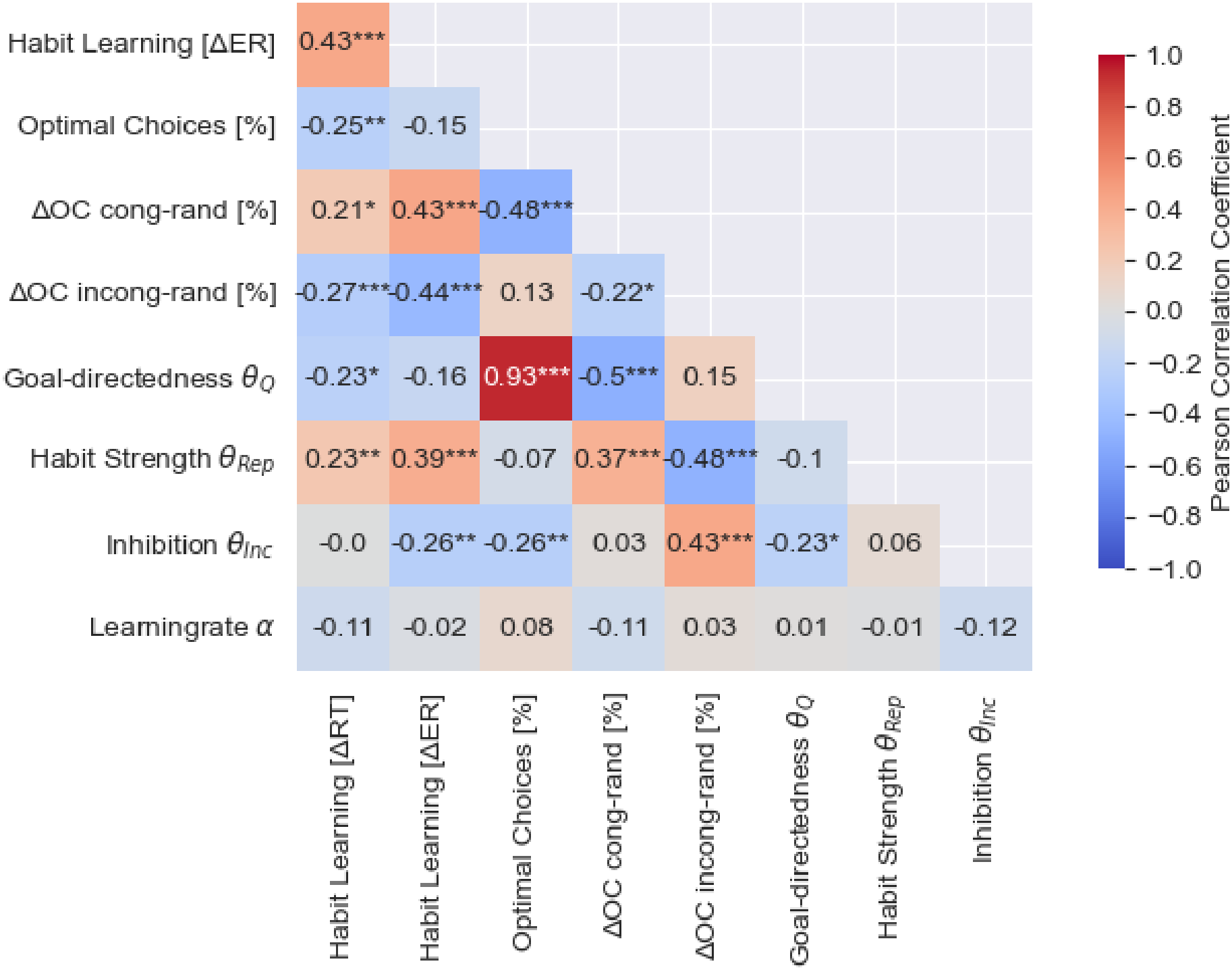
Heatmap of correlations between behavioral task outcomes and inferred reinforcement learning model parameters on subject-level. The number and colors represent Pearson correlation coefficients. P-values are Bonferroni-corrected for multiple comparison of the 9 variables. Statistical significance is indicated by asterisks. ΔER = difference in error rate between single-target trials in sequential and random blocks. ΔRT = difference in reaction time between single-target trials in sequential and random blocks. ΔOC = difference in optimal choice rate between dual-target trials in sequential blocks (only congruent or incongruent trials) and random blocks.

**Figure S7.**
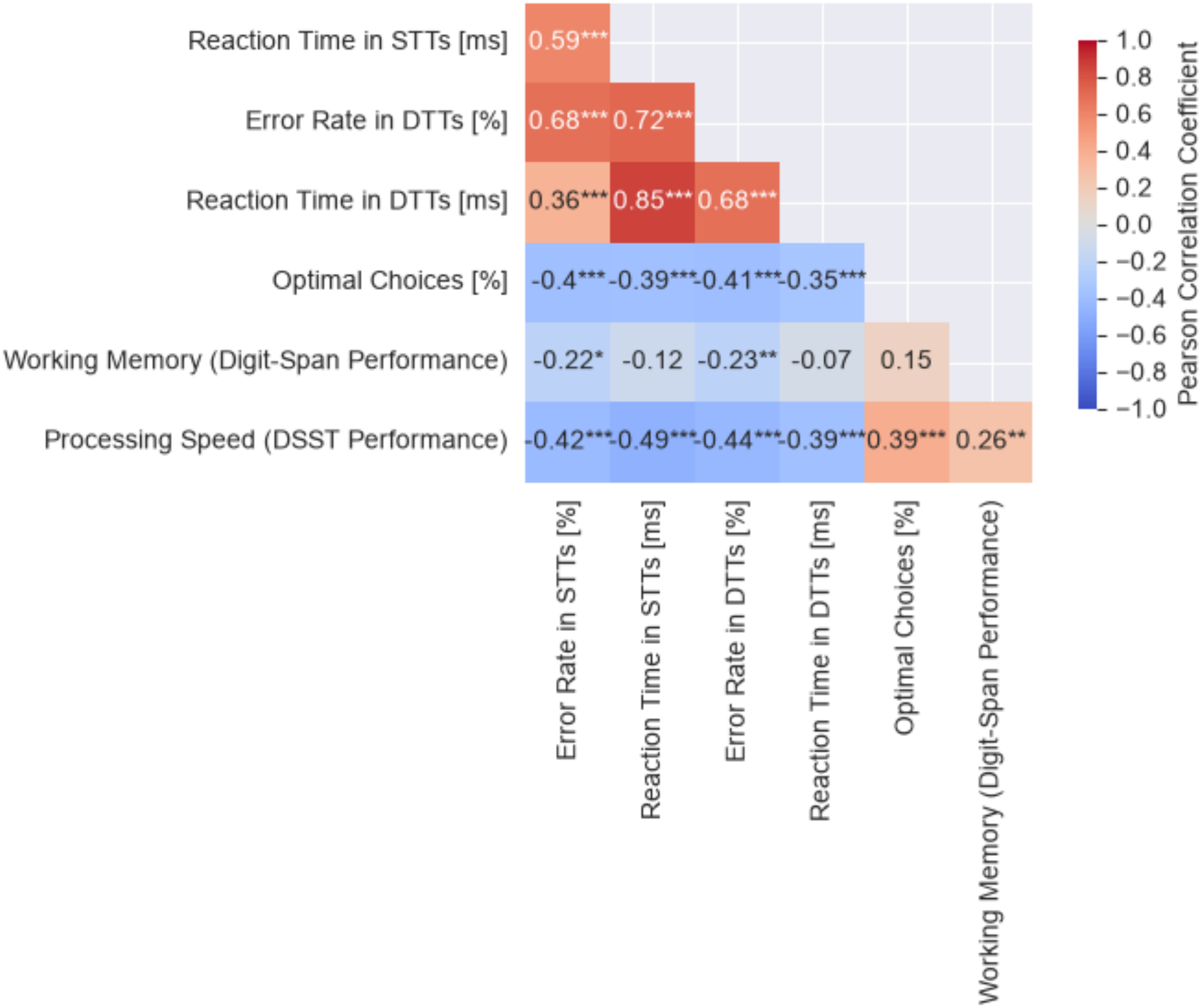
Heatmap of correlations between behavioral task outcomes and cognitive covariates on subject-level. The number and colors represent Pearson correlation coefficients. P-values are Bonferroni-corrected for multiple comparison of the 6 variables. Statistical significance is indicated by asterisks. STTs = single-target trials. DTTs = dual-target trials. DSST = Digit-Symbol-Substitution-Test.

**Figure S8.**
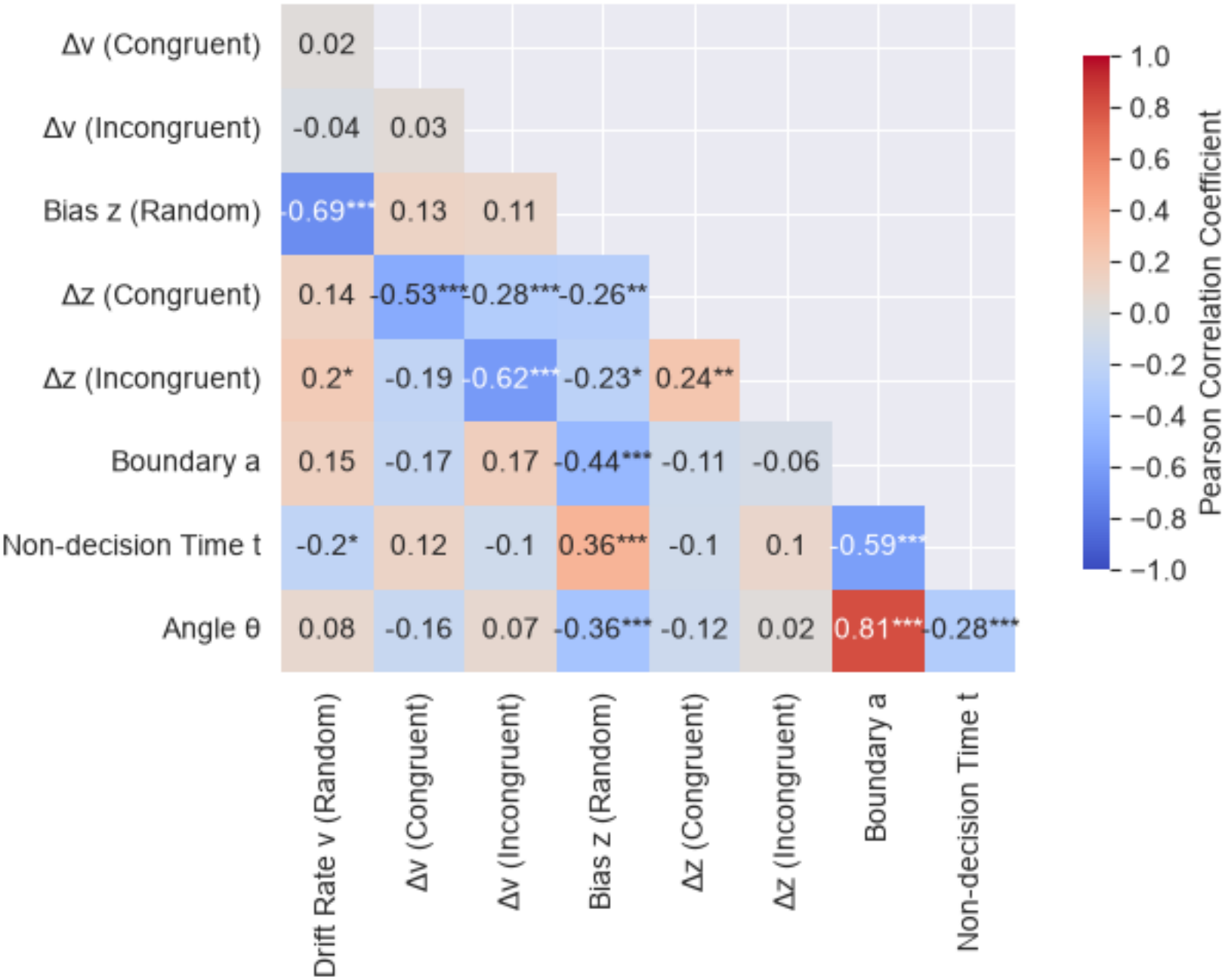
Heatmap of correlations between inferred drift-diffusion model parameters averaged across day per subject. The number and colors represent Pearson correlation coefficients. P-values are Bonferroni-corrected for multiple comparison of the 9 variables. Statistical significance is indicated by asterisks. Δz/Δv = deviance of bias or drift in congruent or incongruent condition compared to the baseline random condition.

## Notes

https://github.com/jeffensen/actionsequence_aud

### Competing Interest Statement

The authors have declared no competing interest.

